# Characterization of DNA methylation profiles obtained from long-read sequencing of 12,983 All of Us participants

**DOI:** 10.64898/2026.12.02.770950

**Authors:** Sarbani Thakur, James L Li, Sabrina Chang, Niyati Jain, Lin S Chen, Brandon L Pierce

## Abstract

**Background:** Long-read whole genome sequencing (lrWGS) enables direct measurement of DNA methylation (DNAm) across all ∼28 million human CpGs, including repetitive and structurally complex regions poorly captured by methylation arrays or short-read bisulfite sequencing. As large biobanks increasingly use lrWGS for genotyping, systematic approaches are needed to process, quality control, characterize technical and biological variation, and assess agreement between sequencing platforms in cohort-level DNAm data.

**Results:** We extracted DNAm calls from lrWGS BAM files for 11,789 PacBio and 2,029 Oxford Nanopore Technologies (ONT) samples in All of Us (AoU). Following platform-specific quality control, we retained 22.8 million PacBio and 23.4 million ONT CpGs and generated methylation and coverage matrices. Principal component analysis identified methylation calling models as the largest source of variation, followed by blood cell composition and ancestry. Among 835 samples sequenced on both platforms, DNAm estimates were highly correlated between platforms (median r = 0.94), while agreement in person-specific variation, assessed after mean-centering each CpG, was low as expected (median r = 0.11). Array-trained epigenetic clocks correlated more strongly with chronological age on ONT than PacBio. Blood-trained clocks outperformed pan-tissue clocks on both platforms. PacBio clock performance improved with increasing coverage.

**Conclusions:** This study provides large-scale characterization of DNAm profiles from both PacBio and ONT sequencing in a diverse AoU cohort. Our findings highlight sources of technical and biological variation, platform differences, and validation of lrWGS-based epigenetic clock performance. We provide quality-controlled DNAm matrices for AoU and processing pipelines, establishing a resource for future large-scale lrWGS DNAm studies.

## Background

DNA methylation (DNAm) is an epigenetic modification of DNA that plays a critical role in gene regulation. In humans, the predominant form of DNAm is methylation of the fifth carbon of cytosine to form 5-methylcytosine (5mC) at cytosine-guanine (CpG) dinucleotides [1]. 5mC patterns reflect chromatin state, accessibility, and histone features [2–4].

In human studies, DNAm shows well established associations with chronological age, environmental exposures, and inherited genetic variation [5–7]. DNAm at age-associated CpGs have also been used to develop epigenetic clocks that estimate chronological age and aging-related phenotypes [8–10]. Epigenome-wide association studies (EWAS) have linked DNAm at specific CpGs to a wide range of human traits and diseases [11–13]. Methylation quantitative trait locus (mQTL) studies have identified genetic determinants of DNAm across multiple tissue- and cell-types, with some mQTLs colocalizing with genome-wide association studies (GWAS) loci [14–16]. However, these studies have largely relied on methylation arrays [17–19], which measure DNAm at <1 million of the ∼28 million CpGs in the human genome. Whole-genome bisulfite sequencing (WGBS) provides substantially broader CpG coverage [20,21], but both approaches require chemical conversion of DNA to distinguish methylated from unmethylated cytosines, rather than detecting methylation directly.

Long-read whole-genome sequencing (lrWGS) technologies, including Pacific Biosciences (PacBio) and Oxford Nanopore Technologies (ONT), enable DNAm detection directly from signals generated during sequencing, without chemical conversion [22]. PacBio identifies methylated bases through changes in DNA polymerase kinetics [23], whereas ONT detects base modifications through changes in electrical current as DNA passes through nanopores [24]. Both platforms measure DNAm at nearly all ∼28 million CpG sites, including those in repetitive and structurally complex regions that are difficult to assess with arrays or short-read bisulfite sequencing. Long reads can also link DNAm patterns to individual haplotypes, enabling allele-specific analyses [25,26]. However, long-read DNAm estimates are model-based predictions from sequencing signals, and their accuracy can vary across CpGs and depends on sequencing chemistry, methylation calling models, and coverage [27].

Previous studies have compared PacBio and ONT methylation in single reference genomes, such as HG002 and the telomere-to-telomere CHM13 cell line, mainly to evaluate methylation-calling tools, and reported high genome-wide correlation between platforms [28–31]. lrWGS is now being used for genotyping in major biobanks and consortia [32–35], and recent studies have begun to assess the quality of methylation data from these cohorts. Sigurpalsdottir et al. [36] compared ONT methylation from 7,179 Icelandic genomes with oxidative bisulfite and PacBio sequencing of 50 individuals and introduced CpG-level quality filters that improved agreement with bisulfite-based measurements. However, previous comparison of PacBio and ONT DNAm data has been limited by relatively few individuals sequenced on both platforms. Additional research is needed to establish how lrWGS methylation data from large cohorts should be processed and analyzed. This includes platform-specific quality control, characterization of the technical and biological sources of DNAm variation, and the agreement in DNAm estimates across platforms.

The All of Us (AoU) Research Program, one of the largest biobanks in the United States, provides aligned BAM files with per-read base-modification tags (MM, which records the positions of modified bases along each read, and ML, which records the probability of each modification call) [27] for 12,289 PacBio and 2,144 ONT long-read genomes in its version 9 (v9) release [35,37]. In this study, we derive CpG-level DNAm estimates from these files, apply platform-specific quality control, and construct cohort-level methylation and coverage matrices comprising 11,789 PacBio and 2,029 ONT samples from 12,983 unique AoU participants. We characterize (i) methylation distributions, variability, and missingness on each platform; (ii) the technical and biological sources of methylation variation; (iii) cross-platform concordance in 835 individuals sequenced on both platforms; and (iv) the performance of array-trained epigenetic clocks on each platform. We also contribute quality-controlled methylation and coverage matrices through the AoU Researcher Workbench to registered users of the Controlled Tier, providing a resource and foundation for future large-scale lrWGS methylation studies.

## Results

### Characteristics of the All of Us long-read methylation data

The All of Us v9 release included 13,280 PacBio HiFi and 2,144 ONT lrWGS datasets, with 835 samples sequenced on both platforms. Of those, 12,289 PacBio and all ONT samples carried base-modification (MM/ML) tags (Table 1). The 991 PacBio genomes without methylation tags were sequenced at HudsonAlpha (HA).

**Table 1.** Characteristics of All of Us lrWGS samples.

|  | **PacBio HiFi** | **Oxford Nanopore 5mC (ONT)** |
|---|---|---|
| **Total lrWGS Samples** | 13280 | 2144 |
| **lrWGS Samples with DNAm** | 12289 | 2144 |
| **Sequencing Centers** |  |  |
| Baylor College of Medicine (BCM) | 748 (6.1) | 1031 (48.1) |
| Broad Institute (BI) | 9934 (80.8) | 0 |
| HudsonAlpha (HA) | 1210 (9.8) | 0 |
| Johns Hopkins University (JHU) | 0 | 717 (33.4) |
| University of Washington (UW) | 397 (3.2) | 396 (18.5) |
| **Genetic Ancestries<sup>a</sup>** |  |  |
| African (AFR) | 3121 (25.4) | 313 (14.6) |
| Admixed American (AMR) | 2794 (22.7) | 1663 (77.6) |
| East Asian (EAS) | 1497 (12.2) | 28 (1.3) |
| European (EUR) | 3097 (25.2) | 113 (5.3) |
| Middle Eastern (MID) | 497 (4.0) | ≤20<sup>b</sup> |
| South Asian (SAS) | 1260 (10.3) | ≤20 |
| Ancestry not available<sup>c</sup> | 23 (0.2) | ≤20 |

**<sup>a</sup>** Genetic ancestry groups were taken from the All of Us srWGS genetic ancestry predictions, which describe genetic similarity to the 1000 Genomes Project and Human Genome Diversity Project reference populations (N=3,942). All of Us projected each participant onto the first 16 principal components of the reference samples and assigned to the most similar of six groups (AFR, AMR, EAS, EUR, MID, SAS) using a random forest classifier [38].<sup>b</sup> Counts between 1 and 20 are not shown, as required by the All of Us Data and Statistics Dissemination Policy, to protect participants from re-identification [39].<sup>c</sup> Long-read samples without an srWGS ancestry prediction.

PacBio sequencing of AoU samples was performed across four centers, with most samples analyzed at the Broad Institute (BI; 80.8%), followed by HudsonAlpha (HA; 9.8%), Baylor College of Medicine (BCM; 6.1%), and the University of Washington (UW; 3.2%). ONT sequencing was performed at BCM (48.1%), Johns Hopkins University (JHU; 33.4%), and UW (18.5%) (Table 1).

The PacBio and ONT datasets differed in genetic ancestry composition. PacBio samples were ancestrally diverse, with similar proportions of African (AFR; 25.4%), European (EUR; 25.2%) and Admixed American (AMR; 22.7%) ancestries, followed by East Asian (EAS; 12.2%), South Asian (SAS; 10.3%) and Middle Eastern (MID; 4.0%) ancestries. In contrast, the ONT samples were predominantly of AMR ancestry (77.6%), followed by AFR (14.6%) and EUR (5.3%) ancestry (Table 1).

Project reference populations (N=3,942). All of Us projected each participant onto the first 16 principal components of the reference samples and assigned to the most similar of six groups (AFR, AMR, EAS, EUR, MID, SAS) using a random forest classifier [38].^b^ Counts between 1 and 20 are not shown, as required by the All of Us Data and Statistics Dissemination Policy, to protect participants from re-identification [39].^c^ Long-read samples without an srWGS ancestry prediction.

Sequencing chemistries and methylation calling models varied across AoU centers, with PacBio samples sequenced using Revio or Sequel IIe chemistry and processed using Jasmine or Primrose methylation callers (Fig. 1a). ONT samples were sequenced using R9.4.1 or R10.4.1 flow cells and processed using Guppy or Dorado methylation callers (Fig. 1b). Mean genome-wide sequencing coverage also differed across centers, with PacBio samples at BI and HA having a median of 15x for the sample-level mean coverage, compared with 33x at BCM and UW (Fig. 1c). ONT median of the sample-level mean coverage was more uniform across centers and higher than most PacBio samples, with a median of 34x (Fig. 1d).

**Fig. 1.**
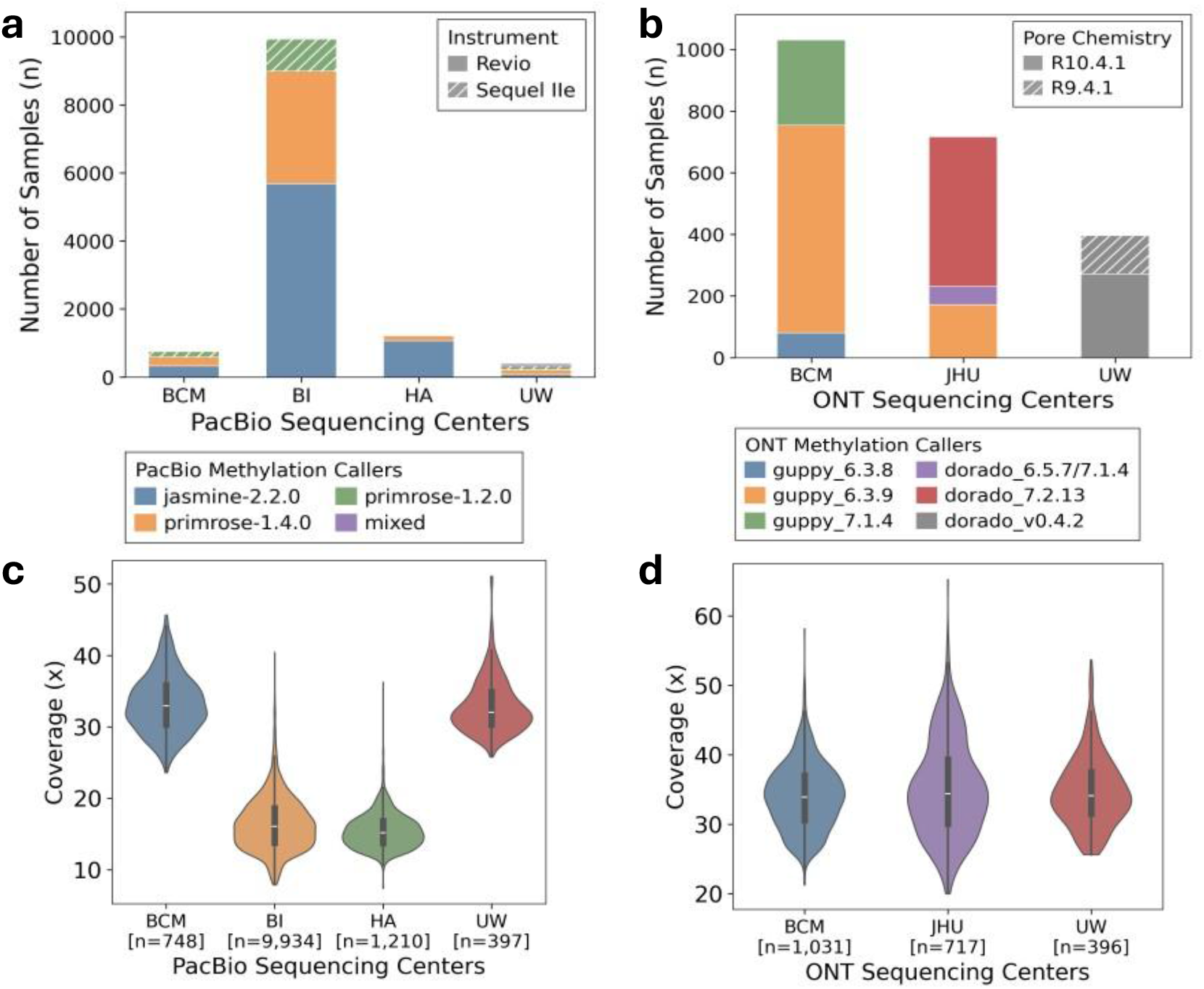
Sequencing centers, instruments (technology), methylation callers, and coverage for AoU lrWGS samples. **a** Number of PacBio samples (n = 12,289) sequenced at each center, by the methylation caller and PacBio platform. “Mixed” indicates samples with multiple callers used. **b** Number of ONT samples (n = 2,144) sequenced at each center, by methylation caller on ONT chemistry (R10.4.1 and R9.4.1). **c** Distribution of mean genome-wide coverage for PacBio samples by sequencing center. **d** Distribution of mean genome-wide coverage for ONT samples by sequencing center. Inner boxes show the median (white line) and interquartile range, and whiskers extend to 1.5 × the interquartile range. Coverage values were obtained from All of Us long-read auxiliary data file.

### Platform-specific quality control of samples and CpGs

We derived CpG-level methylation estimates from aggregated, unphased reads on both platforms, using pb-CpG-tools [40] for PacBio (mapping quality ≥ 10, coverage ≥ 4) and modkit [41] for ONT (see Methods, Additional file 1: Fig. S1, S2). On both platforms, reads from the two strands of each CpG dinucleotide were pooled into a single estimate per site, using the default strand-combining procedure in pb-CpG-tools and combined-strands option in modkit. For sample-level quality control (QC), we identified 27 duplicates among the 12,289 PacBio BAM (with MM/ML tags) files, leaving 12,262 unique samples (Table 2). After we excluded samples flagged by AoU quality control (473 PacBio and 115 ONT), the final matrices included 11,789 PacBio and 2,029 ONT samples from 12,983 unique participants, of whom 835 were sequenced on both platforms.

**Table 2.**
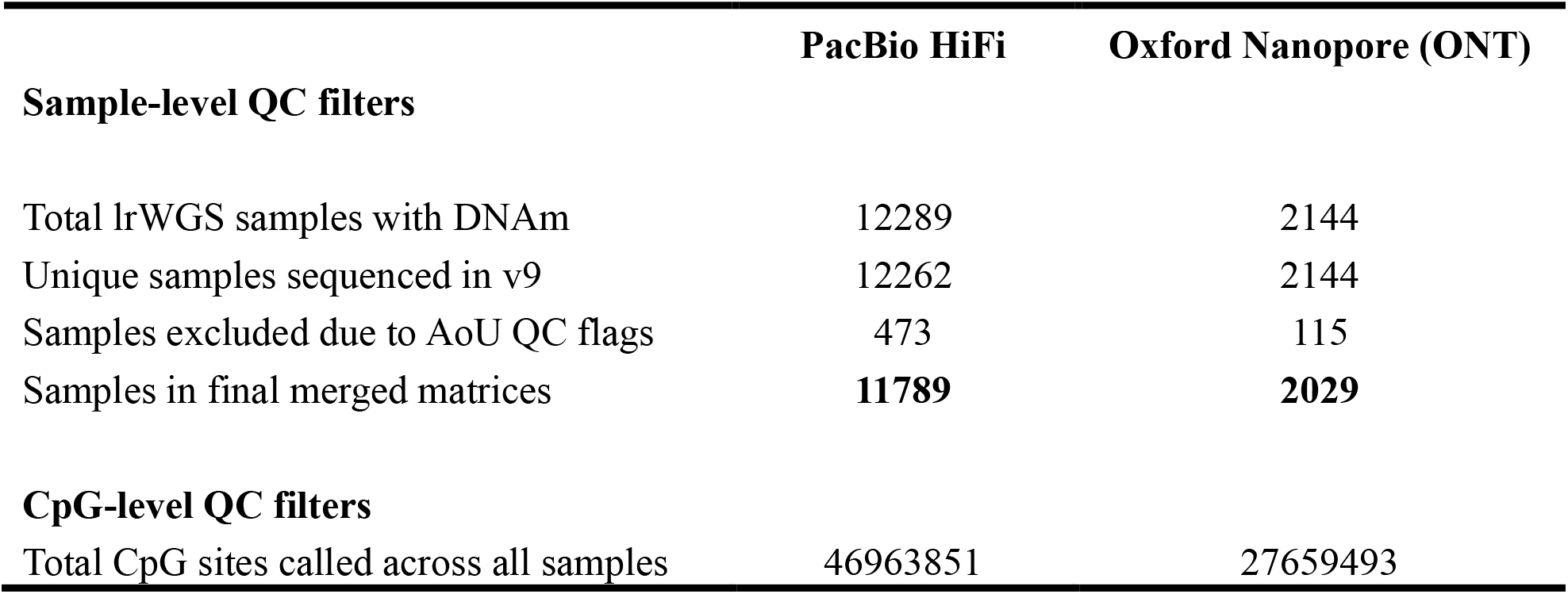
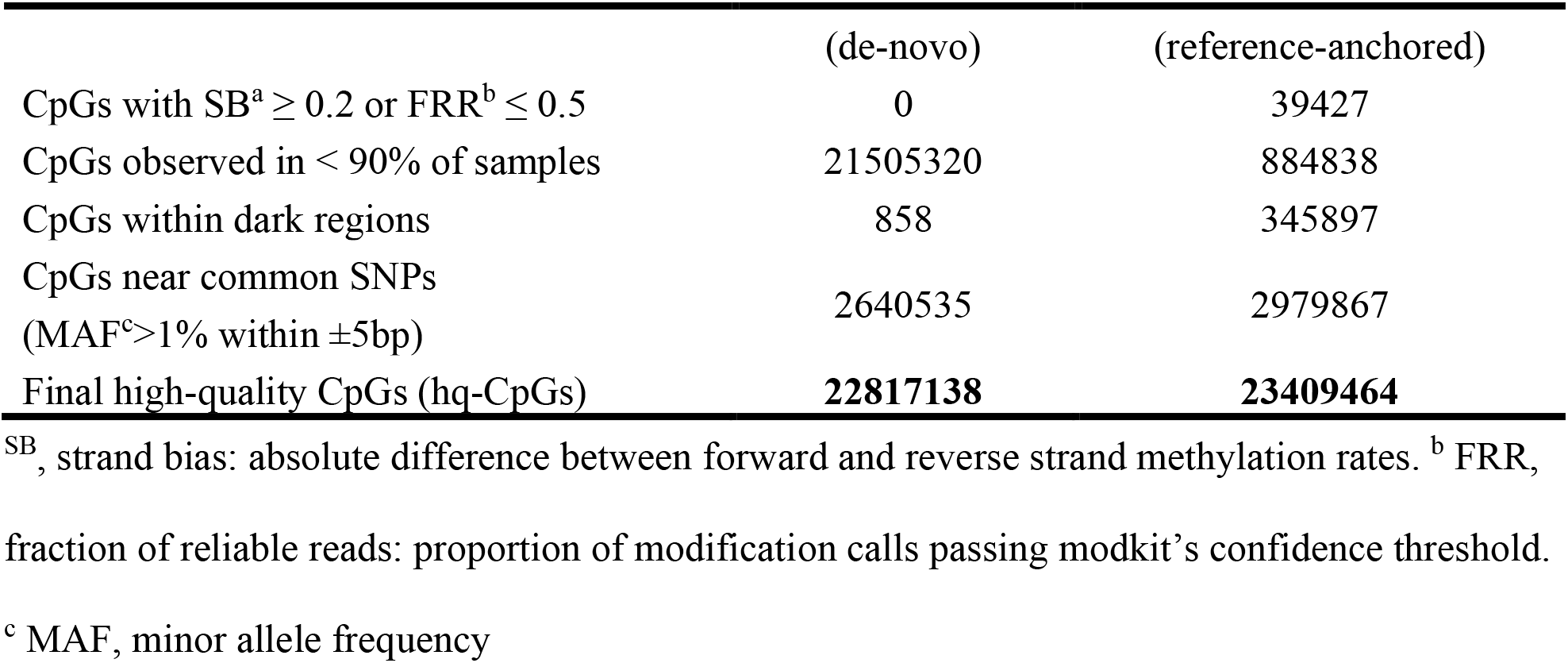
Sample- and CpG-level quality control filters applied to AoU lrWGS samples.

|  | **PacBio HiFi** | **Oxford Nanopore (ONT)** |
|---|---|---|
| **Sample-level QC filters** |  |  |
| Total lrWGS samples with DNAm | 12289 | 2144 |
| Unique samples sequenced in v9 | 12262 | 2144 |
| Samples excluded due to AoU QC flags | 473 | 115 |
| Samples in final merged matrices | **11789** | **2029** |
| **CpG-level QC filters** |  |  |
| Total CpG sites called across all samples | 46963851 | 27659493 |
|  | (de-novo) | (reference-anchored) |
| CpGs with SB<sup>a</sup> ≥ 0.2 or FRR<sup>b</sup> ≤ 0.5 | 0 | 39427 |
| CpGs observed in < 90% of samples | 21505320 | 884838 |
| CpGs within dark regions | 858 | 345897 |
| CpGs near common SNPs<br>(MAF<sup>c</sup>>1% within ±5bp) | 2640535 | 2979867 |
| Final high-quality CpGs (hq-CpGs) | **22817138** | **23409464** |

<sup>SB</sup>, strand bias: absolute difference between forward and reverse strand methylation rates. <sup>b</sup> FRR, fraction of reliable reads: proportion of modification calls passing modkit’s confidence threshold. <sup>c</sup> MAF, minor allele frequency

Next, we sequentially applied CpG-level filters within each platform (Table 2). PacBio methylation was called in de novo mode (the default for pb-CpG-tools), which identifies CpG sites from the consensus sequence of the reads at each position, yielding 46,963,851 CpGs in the union across samples, whereas ONT methylation was called at CpG sites in the GRCh38 reference, yielding 27,659,493 CpGs. For ONT, we first assessed methylation calling reliability using strand bias (SB) and fraction of reliable reads (FRR) measures introduced by Sigurpalsdottir et al. [36]. CpG methylation is typically symmetric across the two DNA strands [42], and hemi-methylated CpGs are rare [43], so a large difference between strands points to unreliable methylation calls. We defined SB as the absolute difference between forward- and reverse-strand methylation rates, and FRR as the proportion of modification calls passing modkit’s confidence threshold among calls classified as valid or failed. Previous comparisons with oxidative bisulfite sequencing [36] showed lower concordance for CpGs with SB≥0.2 or FRR≤0.5. To calculate these metrics corresponding to our cohort, we generated strand-specific methylation files for a random subset of 500 ONT samples (chosen for computational feasibility) and pooled read counts across samples before estimation at each CpG (Methods). These filters identified 39,427 CpGs (0.14%), which were then excluded from all 2,029 ONT samples (Additional file 1: Fig. S3). We did not apply these filters to PacBio, because the pb-CpG-tools model-based pileup reports a single strand-combined methylation score per CpG and does not output failed or low-confidence calls, so neither metric could be computed in those samples.

For both platforms, we subsequently removed CpGs present in fewer than 90% of samples. This removed 21,505,320 PacBio CpGs (45.8%), consistent with many de novo CpG sites, each being observed in a very small number of samples, and 884,838 reference-based ONT CpGs (3.2%).

Next, we excluded CpGs overlapping platform-specific long-read dark regions characterized by low sequencing coverage or poor read mapping [44], using lists from the Ebbert laboratory for PacBio [45] and ONT [44] (Methods). These regions can yield unreliable methylation estimates because of insufficient coverage or ambiguous read alignment [36]. This filter removed 858 additional PacBio CpGs and 345,897 ONT CpGs. In PacBio, many CpGs overlapping dark regions were already dropped by the preceding 90% presence filter, leading to a low number of exclusions in this step. Further, we excluded CpGs within 5 bp of a common single-nucleotide polymorphism (SNP; minor allele frequency > 1% in AoU short-read sequencing data restricted to 11,789 PacBio participants), as nearby sequence variation can affect methylation accuracy, while variants disrupting CpG dinucleotides can introduce genotype-dependent differences in methylation measurements [46]. This step removed 2,640,535 PacBio and 2,979,867 ONT CpGs. The final QC’d matrices contained 22,817,138 hq-CpGs (high-quality CpGs passing all filters) for PacBio and 23,409,464 for ONT.

Post-QC, the missing methylation values in the matrices were imputed using the median methylation level at each CpG across samples, separately for each platform. Each methylation matrix is accompanied by a corresponding unimputed coverage matrix, enabling users to apply additional coverage thresholds and distinguish observed from imputed methylation values.

### DNAm estimates: distribution, variability and missingness

PacBio’s pb-CpG-tools package reports two estimates per CpG: a model-based (continuous) estimate from its pileup model, and a discretized estimate equal to the percentage of methylated reads [47]. For ONT, modkit reports a single estimate, the percentage of valid modification calls classified as 5mC [41]. All three estimates showed a bimodal distribution, with most CpGs either highly methylated or largely unmethylated (Fig. 2a). Compared with ONT and PacBio discretized measures, PacBio model-based estimates were compressed toward intermediate values, as the pileup model [27,40,48] does not assign values at exactly 0% or 100%. PacBio discretized estimates showed a small peak at exactly 50%, a technical artifact in which CpGs covered by an even number of reads are assigned exactly 50% methylation when half of the reads are called methylated. Because discretized estimates are limited to the values possible for a given read count, we used PacBio continuous estimates in the merged matrices and all downstream analyses.

**Fig. 2.**
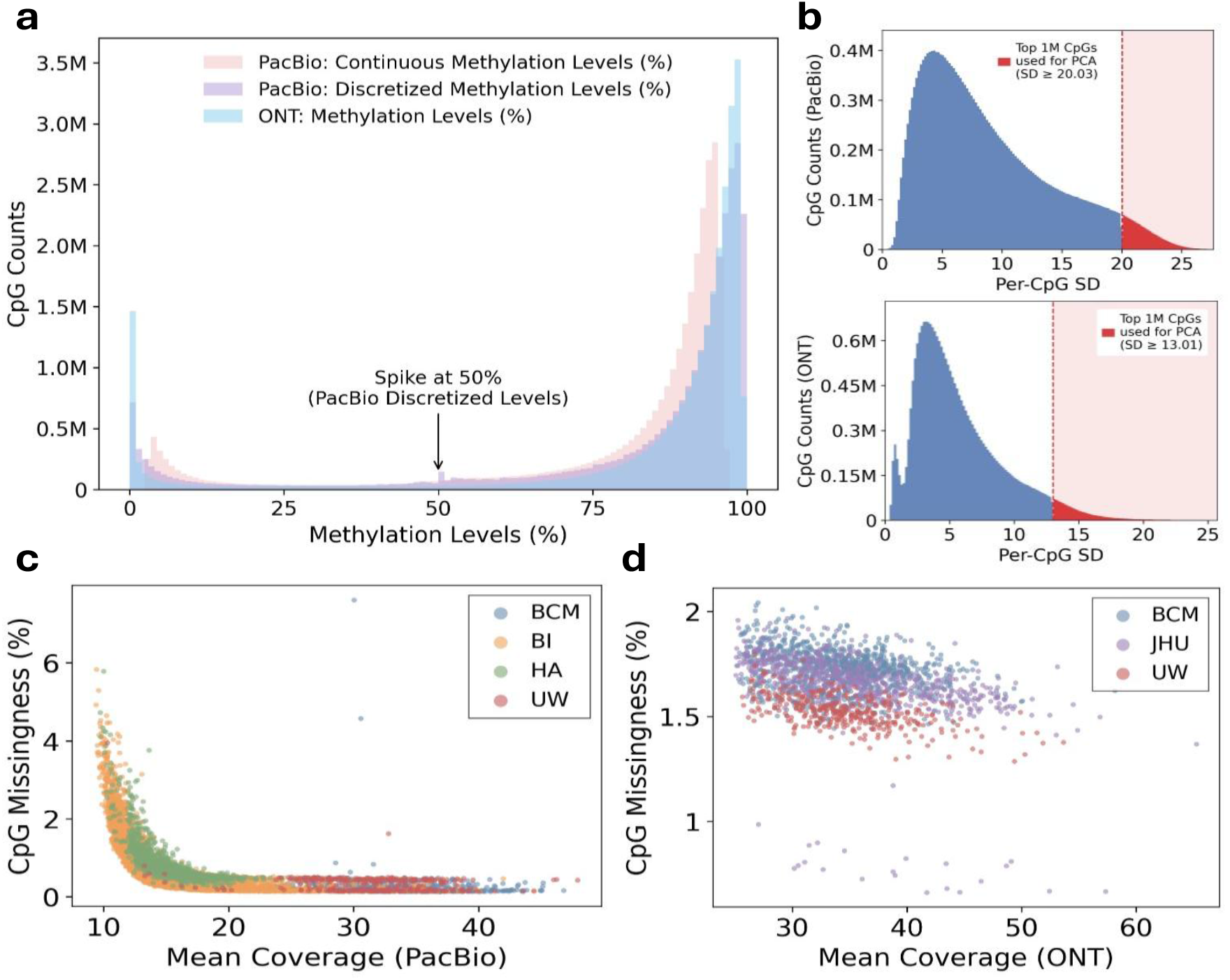
Methylation distribution, per-CpG variability and per-sample missingness for PacBio (n=11,789) and ONT (n=2,029) samples from AoU. **a** Distribution of mean DNAm levels for all CpGs, for PacBio model-based (continuous) estimates, PacBio discretized estimates and ONT estimates. The arrow marks the spike at 50% in the PacBio discretized levels. **b** Distribution of the per-CpG standard deviation (SD) of methylation for all PacBio CpGs (top) and all ONT CpGs (bottom). The dashed red line marks the SD above which the 1 million most variable CpGs were selected for principal component analysis. **c** Per-sample CpG missingness for PacBio samples plotted against mean coverage, colored by sequencing center. **d** Per-sample CpG missingness for ONT samples plotted against mean coverage, colored by sequencing center.

Per-CpG variability across samples, measured as the standard deviation (SD) of methylation, was right-skewed on both platforms (Fig. 2b). Most CpGs showed relatively low variability, and a smaller subset showed substantially greater variation across individuals. PacBio CpGs showed a broader SD distribution than ONT CpGs. Based on these calculations, we selected the 1 million most variable CpGs [49] on each platform for principal component analysis (PCA), corresponding to SD thresholds of 20 for PacBio and 13 for ONT.

Finally, we evaluated the relationship between sequencing coverage and per-sample DNAm missingness, defined as the percentage of hq-CpGs with no methylation call in a sample. PacBio missingness fell sharply as coverage increased from about 10x to 20x and remained below 0.5% above 20x. The samples with the highest missingness of ∼6% were low-coverage samples from BI and HA (Fig. 2c). ONT missingness was uniformly low (mean 1.66%), varied little with coverage between 25x and 65x, and differed slightly by center (mean 1.72% at BCM, 1.64% at JHU and 1.52% at UW) (Fig. 2d)

### Technical and biological sources of methylation variation

To characterize the sources of DNAm variation, we performed PCA on the 1 million most variable CpGs on each platform. We calculated principal components (PC) using 10,754 PacBio and 1,857 ONT samples with complete age and genetic ancestry data. Associations between covariates and PCs were assessed in the subset of 3,840 PacBio and 397 ONT samples with available white blood cell (WBC) counts derived from electronic health records (EHR) (Fig. 3). We regressed each of the top 10 PCs jointly on technical covariates (sequencing centers; platform i.e. sequencing instrument in PacBio or ONT chemistry; DNA extraction method, i.e. AutoGen (automated salt-precipitation) or Chemagen (magnetic-bead based); methylation calling model and coverage), biological covariates (genetically determined sex, predicted ancestry and age) and WBC proportions (Additional file 2: Fig. S1, S2).

**Fig. 3.**
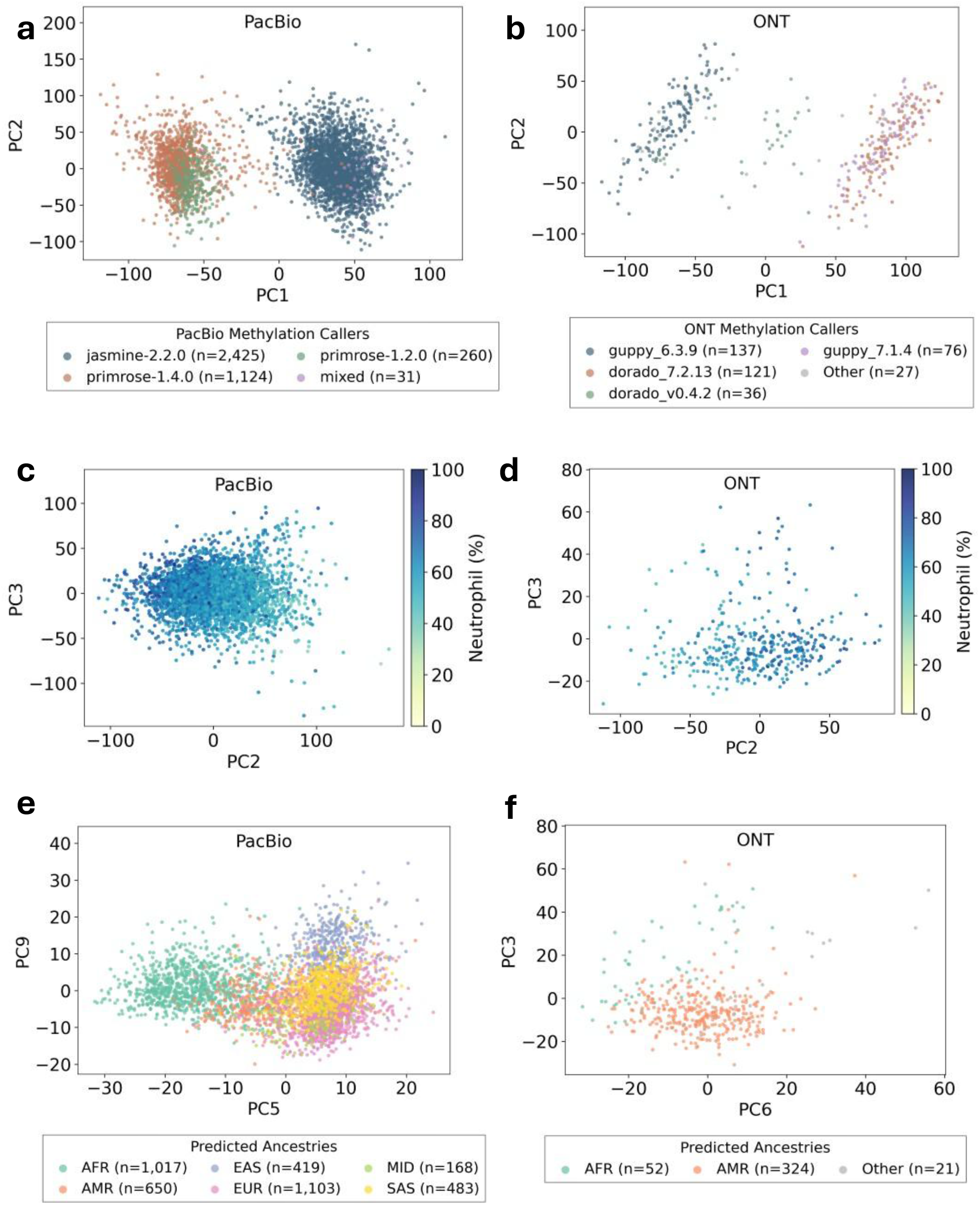
Principal components of DNAm variation in PacBio and ONT AoU samples. PCs were computed from the 1 million most variable CpGs, separately for PacBio (n = 10,754) and ONT (n = 1,857) samples. Association between PCs and covariates was restricted to 3,840 PacBio and 397 ONT samples with blood cell counts available. **a** PacBio PC1 against PC2, colored by methylation caller. **b** ONT PC1 against PC2, colored by methylation caller. **c** PacBio PC2 against PC3, colored by neutrophil proportion (%). **d** ONT PC2 against PC3, colored by measured neutrophil proportion (%) from EHR. **e** PacBio PC5 against PC9, colored by genetically predicted ancestry. **f** ONT PC6 against PC3, colored by genetically predicted ancestry. Numbers in the keys are the number of samples in each group. Groups with 20 or fewer samples are combined as “Other”, in line with the All of Us Data and Statistics Dissemination Policy. For each covariate, the PCs plotted are those most strongly associated with it in a joint regression of each PC on technical and biological covariates.

We first examined associations among the technical covariates, using Cramer’s V for pairs of categorical covariates and the correlation ratio (η) for categorical covariates against coverage. Both range from 0 (no association) to 1 (complete association). For PacBio, the sequencing center was strongly associated with coverage (η = 0.81), and sequencing instrument and methylation callers were perfectly associated (Cramer’s V = 1.0). For ONT, the sequencing center was strongly associated with the methylation callers (V = 0.92), which was in turn associated with DNA extraction method (V = 0.66) and ONT chemistry (V = 0.48) (Additional file 2: Fig. S3). Among white blood cell types, neutrophil and lymphocyte proportions were highly correlated on both platforms (Pearson r = 0.94 in PacBio and 0.96 in ONT), so we included only neutrophil proportions in the regression model, to avoid collinearity (Additional file 2: Fig. S4).

Among technical covariates, the methylation calling model was the largest source of variation on both platforms. For PacBio, PC1 clearly separated samples called with jasmine from those called with primrose (partial R^2^ = 0.63; Fig. 3a). For ONT, PC1 clearly separated samples by methylation callers (partial R^2^ = 0.89; Fig. 3b) and was also associated with ONT chemistry (partial R^2^ = 0.16; Additional file 2: Fig. S5), which was further captured by PC4 (partial R^2^ = 0.32). Coverage did not show a strong association with any PC.

Biological covariates were captured by subsequent PCs. PC2 reflected cell composition on both platforms, with higher PC2 values corresponding to differences in EHR-derived neutrophil proportion (partial R^2^ = 0.21 in PacBio; Fig. 3c and partial R^2^ = 0.29 in ONT; Fig. 3d). Genetic ancestry was distributed across multiple PCs. For PacBio (Fig. 3e), PC5 separated AFR samples from other groups (partial R^2^ = 0.39) and PC9 separated EAS samples (partial R^2^ = 0.50). In ONT, PC6 (partial R^2^ = 0.36) and PC3 (partial R^2^ = 0.14) separated AFR from AMR samples (Fig. 3f). Age was associated with PC4 in PacBio (partial R^2^ = 0.19) and PC5 in ONT (partial R^2^ = 0.50), and sex with PC10 in PacBio (partial R^2^ = 0.25) and PC7 in ONT (partial R^2^ = 0.43) (Additional file 2: Fig. S6, S7).

### Cross-platform concordance

We compared PacBio and ONT DNAm in 835 individuals sequenced on both platforms, using non-imputed values at hq-CpGs retained in both datasets. For each individual, methylation levels were highly correlated between platforms across 22.8 million CpGs (median r = 0.94; Fig. 4a). After subtracting the per-CpG mean value across 835 individuals on each platform, we still observed clear positive correlations for each individual (median r = 0.11; Fig. 4b).

**Fig. 4.**
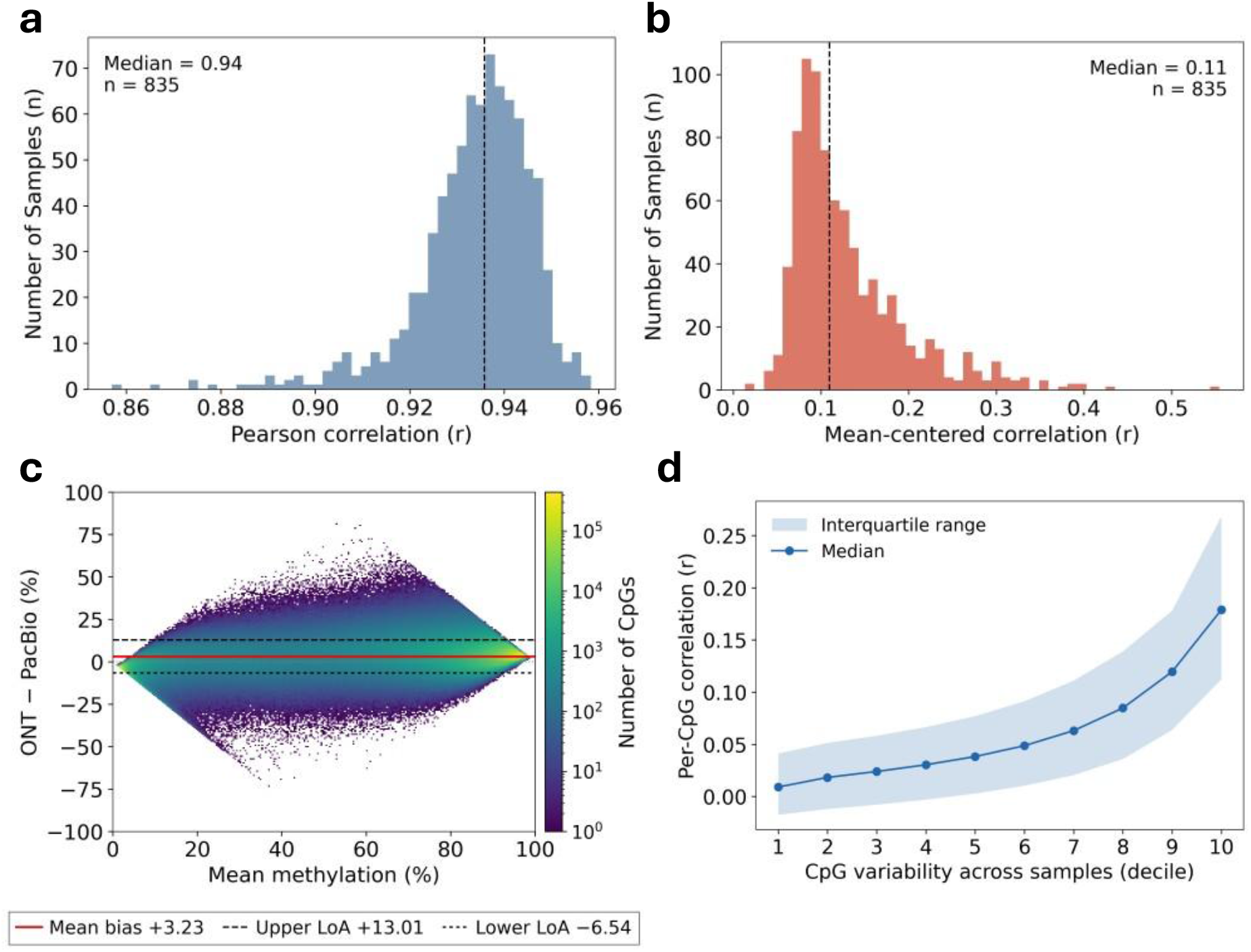
Concordance of DNA methylation between PacBio and ONT among 835 individuals sequenced on both platforms. **a** Distribution of per-individual Pearson correlation (r) coefficients between PacBio and ONT methylation levels across 22.8 million shared CpGs. **b** Distribution of per-individual r value for mean-centered DNAm values. Before correlating, each CpG was centered by subtracting its mean across individuals on each platform. In **a** and **b**, the dashed line marks the median. **c** Bland-Altman plot of per-CpG agreement. Each CpG’s ONT − PacBio difference in mean methylation (percentage points, pp) is plotted against its mean across both platforms, with color showing the number of CpGs per bin (log scale). The red line marks the mean bias, and the dashed lines the 95% limits of agreement (LoA; mean ± 1.96 SD). **d** Per-CpG correlation between PacBio and ONT across all 835 individuals, by decile of between-person variance in methylation (1 = least variable). Points show the median and the shaded band the interquartile range (IQR). Only CpGs with at least 100 paired observations were included.

Across all CpGs, ONT reported higher methylation than PacBio on average, with a mean difference of 3.23 percentage points and 95% limits of agreement from –6.54 to +13.01 percentage points (Fig. 4c). This offset is consistent with the methylation distributions of the two platforms (Fig. 2a), in which PacBio model-based estimates were compressed toward intermediate values while ONT estimates were concentrated closer to 0% and 100%, with most CpGs clustering near 100%.

Per-CpG correlations between platforms across all 835 individuals increased with between-person methylation variance, from a median of about 0.01 among the least variable 10% of CpGs to about 0.18 among the most variable 10% (Fig. 4d). Mean-centered correlation increased with PacBio coverage from 0.05 at 12x to 0.11 at 25x and changed little at higher coverage. Few individuals (n ≤ 20), all sequenced at BI, had coverage below 25x. In contrast, mean-centered correlation did not vary across the observed ONT coverage range (about 25x to 55x) (Additional file 2: Fig. S8).

### Performance of array-trained epigenetic clocks

We evaluated the performance of four array-trained epigenetic clock algorithms applied to AoU lrWGS DNAm data (n =10,754 PacBio and n = 1,857 ONT): the Horvath 2013 pan-tissue clock [8], the Horvath 2018 skin and blood clock [50], the Zhang 2019 blood clock [51] and AltumAge [52]. Most CpGs required by each clock were present among hq-CpGs on both platforms, ranging from 94.6% (370 of 391 Horvath 2018 CpGs in ONT) to 99.5% (20,223 of 20,318 AltumAge CpGs in PacBio) (Fig. 5).

**Fig. 5.**
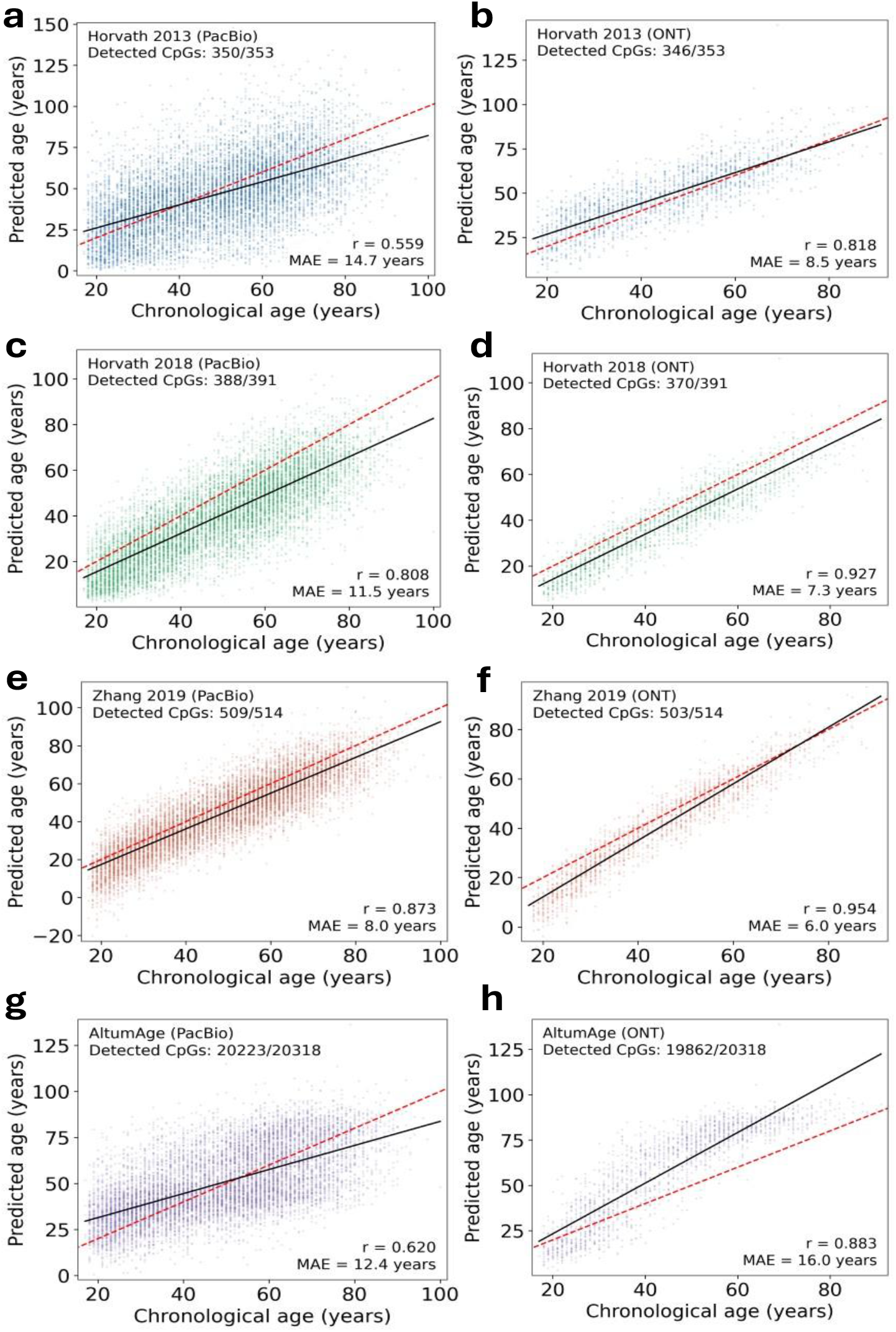
Performance of array-trained epigenetic clock algorithms applied to PacBio and ONT DNAm data. Predicted epigenetic age is plotted against chronological age for four clocks applied to PacBio (n = 10,754) and ONT (n = 1,857) samples. **a** Horvath 2013 pan-tissue clock in PacBio samples. **b** Horvath 2013 clock in ONT samples. **c** Horvath 2018 skin and blood clock in PacBio samples. **d** Horvath 2018 clock in ONT samples. **e** Zhang 2019 blood clock in PacBio samples. **f** Zhang 2019 clock in ONT samples. **g** AltumAge in PacBio samples. **h** AltumAge in ONT samples. Each point is one sample. The number of clock CpGs detected out of the total is shown above each plot, and missing clock CpGs were imputed by the pyaging package. The dashed red line marks equality of predicted and chronological age, and the solid black line is the linear regression fit. Pearson correlation (r) and mean absolute error (MAE, years) are reported.

Predicted age and chronological age showed clear correlation for all four clocks on both platforms. The Zhang clock performed best on both platforms (PacBio r = 0.873, mean absolute error [MAE] = 8 years; ONT r = 0.954, MAE = 6 years), followed by the Horvath 2018 clock (PacBio r = 0.808, MAE = 11.5 years; ONT r = 0.927, MAE = 7.3 years). The Horvath 2013 clock (PacBio r = 0.559, MAE = 14.7 years; ONT r = 0.818, MAE = 8.5 years) and AltumAge (PacBio r = 0.620, MAE = 12.4 years; ONT r = 0.883, MAE = 16 years) performed less well. All four clocks showed higher correlations with chronological age for ONT DNAm data than in PacBio data. MAE was also lower in ONT for every clock except AltumAge (Fig. 5h).

### Performance of epigenetic clocks against sequencing coverage

Clock performance for PacBio samples improved with sequencing coverage (Fig. 6). From the lowest to the highest coverage decile (median coverage ∼12x to 32x), correlations increased for all four clocks. For example, the correlation (r) increased from ∼0.84 to ∼0.92 for the Zhang clock and from ∼0.50 to ∼0.71 for the Horvath 2013 clock, while MAE decreased. In ONT, correlations and MAE varied little across coverage quintiles (median coverage ∼28x to 42x). At comparable coverage of ∼30x, correlations remained lower in PacBio than in ONT for all four clocks.

**Fig. 6.**
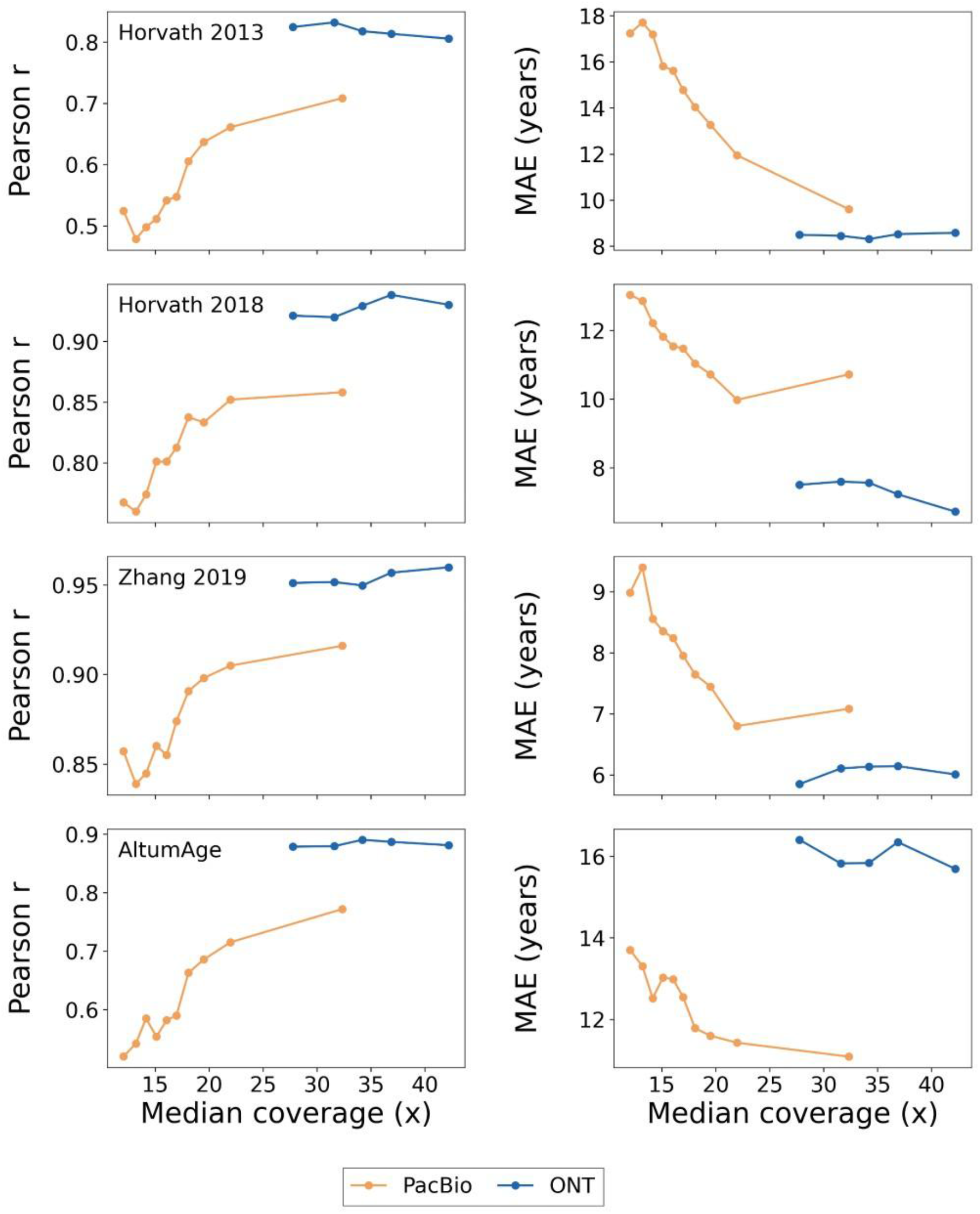
Epigenetic clock performance by sequencing coverage for PacBio and ONT AoU samples. Samples were grouped into bins by mean CpG coverage, using deciles for PacBio (n = 10,754; ∼1,075 samples per bin) and quintiles for ONT (n = 1,857; ∼371 samples per bin). Rows show the Horvath 2013, Horvath 2018, Zhang 2019 blood clock, and AltumAge clocks. The left column shows the Pearson correlation (r) between predicted and chronological age in each bin. The right column shows the mean absolute error (MAE, years) in each bin. Points show the median coverage of each bin.

## Discussion

In this study, we generated quality-controlled DNAm and coverage matrices from lrWGS data for 12,983 AoU participants, comprising 11,789 PacBio and 2,029 ONT samples. This represents one of the largest cohort-level long-read DNAm resources available to date. We applied platform-specific sample and CpG filters, including strand bias and read reliability filters for ONT and shared filters for presence in at least 90% of the samples, dark regions, and common SNPs, retaining >22 million CpGs on each platform. We found that the methylation calling model was the largest source of variation on both platforms, followed by cell composition, ancestry, age, and sex. In 835 individuals sequenced on both platforms, ONT and PacBio showed strong agreement in DNAm estimates across CpGs. Array-trained epigenetic clocks applied to lrWGS DNAm data showed strong correlation with age. Clocks algorithms trained on blood-derived DNAm data performed better than pan-tissue clocks for both platforms, with PacBio performance depending on coverage.

The prominence of the methylation calling model has direct implications for downstream analyses. PC1 reflected the calling model rather than any biological covariate on both platforms. In PacBio, each methylation calling model (jasmine or primrose) was used with only one sequencing instrument (Revio or Sequel IIe), and in ONT, each methylation caller version (Guppy or Dorado) was largely specific to one sequencing center. As a result, the effects of calling models, instruments and centers cannot be separated. Thus, adjusting for the methylation calling model, or PC1 as proxy, would account for these technical effects together. To our knowledge, the impact of methylation callers on lrWGS DNAm data has not been characterized previously at this scale. The next largest sources of DNAm variation were cell type composition and ancestry, consistent with their established effects on blood methylation in array-based studies [53–55]. Because neutrophil and lymphocyte proportions explained nearly the same variation in the AoU datasets, including one of the two is sufficient when blood counts are available. Our assessment of cell type composition was limited by the use of white blood cell proportions derived from EHR data in AoU, measures which were not obtained at the same time as DNA collection for lrWGS [56]. Cell type composition data were available for only 3,840 PacBio and 397 ONT samples. Thus, associations with cell composition are likely underestimated compared to an association based on concurrent measurement.

Consistent with Xu et al. [57], we observed high correlation between platforms across CpGs and non-zero mean-centered correlation. With 835 individuals, we extended this comparison to individual CpGs and found that per-CpG concordance increased with a between-person variance, indicating that low concordance largely reflects limited biological variation at most CpGs. Simulations in the same study suggested that sequencing depth is an important determinant of reproducibility [57]. Our data support this, but only at lower coverages, as concordance increased with PacBio coverage up to about 25x. Above 25x, concordance changed little with increasing coverage, suggesting that platform-specific factors such as chemistry and methylation calling models may contribute more to the remaining differences. We also observed a systematic difference in mean DNAm between platforms, with ONT estimates being 3.2 percentage points higher on average than PacBio. This offset likely reflects differences in how pb-CpG-tools converts per-read calls into CpG-level estimates [40]. Its model-based pileup rarely assigns values at exactly 0% or 100%, and compresses estimates toward intermediate values, lowering estimates at highly methylated CpGs. PacBio discretized estimates, based on the fraction of reads called methylated, have a distribution much closer to that of ONT, so the offset would be likely smaller when compared to these estimates. We used the model-based estimates because the discretized estimates show an artificial excess of values at 50% arising from reads with even-coverage. Given the modest person-specific agreement and this offset, analyses using both platforms should adjust for platforms or analyze them separately.

The two array-trained blood-based clocks (Zhang and Horvath 2018) outperformed the multi-tissue Horvath 2013 clock and AltumAge on both platforms. This is consistent with previous research showing that clock performance depends on the tissue type to which a clock is applied relative to its training data [58]. Unlike the elastic net-based linear clocks, AltumAge which uses the most CpGs among clocks examined, did not perform best in our data and overestimated age in ONT sample. AltumAge is a deep neural network that models nonlinear relationships among CpGs and may therefore be more sensitive to systematic differences between long-read and array-based DNAm measures. For PacBio, clock performance improved with coverage but remained below ONT even at similar coverage levels, indicating that coverage explains only part of the between-platform differences. Platform-specific recalibration, or clocks trained directly on long-read methylation, may therefore be needed to improve age estimation.

After our analyses were completed, AoU released haplotype-resolved PacBio methylation (BAM and BED) files together in August 2026 [59]. To assess whether our unphased estimates agree with these files, we compared both sets in 100 randomly selected PacBio participants, after aggregating the AoU haplotype estimates for each participant by summing coverage and taking coverage-weighted mean of methylation. We then applied our CpG quality-control filters to both.

Post-QC, our unphased matrices retained 22.9 million CpGs compared with 15.6 million in the aggregated AoU set (Additional File 3: Table S1). All CpGs retained in the AoU matrices were a subset of our CpG set. Most of this difference arose at the 90% sample presence filter. The AoU phased files fixed coverage to a minimum of 4 reads on each haplotype and excluded reads not assigned to a haplotype, whereas our unphased files retained CpGs with at least 4 reads in total, while extracting the BED files from the BAMs. Per-sample correlations ranged from 0.960 – 0.994, and agreement was highest in samples with higher coverage (Additional File 3: Fig. S1). At 15.5 million shared CpGs, methylation agreed closely with mean methylation correlation of 0.99 (Additional File 3: Fig. S2).

Our matrices combine reads across haplotypes and therefore do not support allele-specific analyses, for which the haplotype-resolved PacBio methylation files released by AoU can be used. However, many uses of DNAm data do not require haplotype-specific DNAm estimates, including epigenome-wide association studies, epigenetic clocks construction, cell-type deconvolution, and genotype-based mQTL analyses. Our unphased matrices are well suited to these analyses, as they include all reads at each CpG and are processed consistently across PacBio and ONT (for which no haplotype-resolved calls are currently available through AoU). Our comparison with the AoU files involved aggregating haplotype estimates as coverage-weighted mean approximates, rather than reproducing an estimate from pooled reads.

In this work, we analyzed only 5mC calls from ONT to allow comparison with PacBio and did not examine 5hmC, which is available for a subset of 867 ONT samples. Additionally, ONT samples in AoU are predominantly of AMR ancestry, which limits ancestry-specific analyses on that platform. The absence of array-based methylation data for these participants prevented comparison with array data, the most common approach for DNAm measurement in population studies.

As large biobanks and consortia increasingly adopt lrWGS for genotyping purposes, DNAm measured directly from long reads offers genome-wide epigenetic information without additional assays and no extra cost for data generation. Our results demonstrate that lrWGS DNAm data can be extracted and analyzed at large scale, provided that platform-specific processing and technical variation are handled carefully. The AoU v9 release links long-read DNAm with short-read genomes, genotyping arrays, RNA sequencing, proteomics, and electronic health records for many of the same participants [37]. The resource we describe creates opportunities to study the genetic, environmental, and aging-related determinants of DNAm, including in regions of the genome that have been largely inaccessible to arrays and short-read sequencing.

## Conclusions

We present quality-controlled cohort-level methylation and coverage matrices from PacBio and ONT long-read sequencing of 12,983 All of Us participants. Our work makes four main contributions. First, we apply platform-specific quality control to AoU lrWGS data, retaining more than 22 million high-quality CpGs on each platform, and we release the resulting methylation and coverage matrices and processing pipeline. Second, we identify methylation calling model as the largest source of variation in long-read methylation data, followed by cell composition and ancestry, providing a basis for covariate adjustment in EWAS and mQTL studies. Third, we show that PacBio and ONT agree on the overall methylation landscape but weakly on person-specific variation, and that above moderate coverage this agreement is limited more by platform differences than by sequencing depth. Fourth, we find that array-trained blood clocks transfer well to lrWGS data on both platforms. In summary, this work establishes a foundation for large-scale long-read methylation studies and provides practical guidance on their processing, quality-control, covariate adjustment, and cross-platform analysis.

## Methods

We analyzed de-identified data from the All of Us Research program through the Controlled Tier on Workbench 2.0. All participants provided informed consent to the program, and the All of Us research protocol was approved by the NIH All of Us Institutional Review Board.

### AoU cohort

All of Us (AoU) is a longitudinal cohort study that aims to enroll at least one million participants across the United States, with a focus on populations that have been underrepresented in biomedical research. Participants contribute biospecimens, survey responses, and electronic health records (EHR), which are linked to genomic data generated from blood samples [60,61].

We analyzed lrWGS data from the AoU Curated Data Repository version 9 (v9) within the Controlled Tier of the AoU Researcher Workbench. Long-read sequencing in v9 was carried out at five genome centers (BCM, BI, HA, JHU and UW) using PacBio HiFi (Revio or Sequel IIe) or ONT PromethION (R9.4.1 or R10.4.1 flow cells). Genomic quality control for this release is described in the AoU v9 quality control report [37].

In v9, BAM files carrying per-read base-modification (MM/ML) tags were available for 12,289 PacBio and 2,144 ONT samples. Removing duplicate PacBio BAM files left 12,262 unique PacBio samples. After excluding samples flagged by AoU quality control (473 PacBio and 115 ONT) [37], 11,789 PacBio and 2,029 ONT samples remained representing 12,983 unique participants. 835 of these participants had data from both platforms. Following the AoU Data and Statistics Dissemination Policy, we do not report participant counts between 1 and 20.

### AoU covariates

For each participant, we derived age (in years) from the date of birth and the date on which the blood sample used for long-read sequencing was collected, as recorded in the AoU biospecimen data. Age could be determined for 10,754 PacBio and 1,857 ONT samples. We used genetically determined karyotype from AoU genomic data as the sex variable, as it was more complete than self-reported sex at birth. Samples whose karyotype and self-reported sex disagreed had already been removed by AoU quality control.

Genetic ancestry groups (AFR, AMR, EAS, EUR, MID and SAS) were taken from the AoU ancestry predictions based on short-read data and linked to long-read samples through participant ID. White blood cell proportions were taken from complete blood counts in the EHR, which were available for 3,840 PacBio and 397 ONT samples. We included automated counts of neutrophils, monocytes, lymphocytes, basophils, and eosinophils that were reported as a percentage of the leukocytes. We removed outlier measurements for each cell type (defined as below Q1-1.5xIQR or above Q3+1.5xIQR) and averaged the proportions of remaining blood draws for each participant for each cell type.

Technical covariates used in the study were sequencing centers (PacBio: BCM, BI, HA and UW; ONT: BCM, JHU and UW), sequencing instrument for PacBio (Revio or Sequel IIe) or ONT chemistry (R9.4.1 or R10.4.1), DNA extraction methods (AutoGen and Chemagen), methylation calling models (PacBio: jasmine v2.2.0, primrose v1.2.0 and v1.4.0; ONT: guppy v6.3.8, v6.3.9 and v7.1.4, dorado v0.4.2, v7.1.4 and v7.2.13) and mean coverage obtained from the long-read auxiliary file. Samples called with more than one model or version were grouped as mixed [37].

We measured pairwise associations between covariates using Cramér’s V for pairs of categorical variables and the correlation ratio (η, the square root of R^2^ from a one-way analysis of variance) for categorical-continuous pairs. Correlations between white blood cell proportions were measured with Pearson correlation (r).

### Methylation extraction

For PacBio, we used pb-CpG-tools (v2.3.2) [40] to generate per-sample BED files of CpG methylation from the aligned, unphased BAM files provided by AoU. We used the pileup model, de novo CpG site identification, a minimum mapping quality of 10 and a minimum coverage of 4. Reads from both strands were combined into one estimate per CpG. pb-CpG-tools reports a model-based methylation estimate and a discretized estimate (the percentage of reads with methylation probability above 0.5), and we used the model-based (continuous) estimate for all matrices and analyses.

For ONT, we used modkit pileup (v0.6.4) [41] to generate per-sample BED files from the aligned BAM files provided by AoU, using the GRCh38 no-alt reference. Calls were restricted to reference CpG sites, with counts from both strands combined into one record per CpG. For samples basecalled with joint 5mC and 5hmC models, we retained only 5mC records.

Methylation was defined as the fraction of valid modification calls classified as 5mC, and coverage as the number of valid calls.

### Construction of methylation and coverage matrices

For each platform, we split per-sample methylation files by chromosome and merged them into one matrix per autosome, with CpGs as rows and samples as columns. Merging was performed in batches of samples with a streaming merge that reads files in genomic order, keeping memory use constant regardless of sample size. For each chromosome, we produced two matrices with identical rows and columns: one containing methylation estimates and one containing read coverage. CpGs not observed in a sample were recorded as missing in both.

### CpG quality control

We applied CpG filters sequentially within each platform, in the order shown in Table 2. For ONT, we first calculated strand bias (SB) and the fraction of reliable reads (FRR) [36]. We reran modkit without combining strands on 500 randomly selected ONT samples as these metrics require strand-level counts. At each CpG, we pooled read counts across the 500 samples, separately for each strand, before calculating either metric.

We defined SB as the absolute difference in methylation rate between the forward and reverse strands, where the methylation rate on each strand is the proportion of valid calls classified as 5mC. FRR was defined as the proportion of all modification calls at a CpG, across both strands, which passed modkit’s confidence threshold. CpGs with SB ≥ 0.2 or FRR ≤ 0.5 were removed from all ONT samples.

On both platforms, we then removed CpGs present in less than 90% of the samples. Next, we removed CpGs overlapping platform-specific long-read dark regions from the Ebbert laboratory, derived from PacBio and ONT sequencing of 1000 Genomes samples aligned to GRCh38 [44,45]. Dark regions comprise regions with coverage below 5x or where at least 90% of reads have mapping quality below 10. In a pilot analysis of chromosome 21 in PacBio, 2.3% of CpGs overlapped with dark regions, and 97.2% of these were already removed by the 90% presence filter.

Finally, we removed CpGs within 5 bp of a common single-nucleotide polymorphism (SNP) and indels, defined as a variant with allele frequency > 1% among the PacBio participants, calculated from the AoU short-read whole-genome sequencing Allele Count/Allele Frequency (ACAF) threshold call-set. This call-set includes variants with an allele frequency above 1% or an allele count above 100 in any AoU genetic ancestry group. The same SNP list was applied to ONT. Remaining methylation values were imputed with the median of each CpG across samples. Coverage matrices were not imputed.

### Methylation summaries and missingness

For each CpG, we calculated the mean and standard deviation (SD) of methylation across samples, in percentage points. Per-sample missingness was defined as the percentage of CpGs with no methylation call in that sample. It was calculated over CpGs passing the 90% presence filter for PacBio, because de novo calling yields many CpGs present in few samples, and over all reference CpGs in the non-imputed matrices for ONT. Mean coverage for each sample was obtained from the AoU long-read auxiliary metrics file, which reports genome-wide mean sequencing depth per sample.

### Principal component analysis

We performed principal component analysis (PCA) separately for each platform on the 1 million CpGs with the highest variance across samples, centered on each CpG’s mean methylation values. We computed the top 50 principal components (PCs) using prcomp in R across 1,857 ONT samples. For PacBio, PCA was performed on the10,754 samples with complete age and ancestry data. Because this matrix exceeded the size limits of standard singular value decomposition routines, we computed the 10,754 × 10,754 sample cross-product matrix and obtained PC scores from its eigenvectors scaled by the square roots of the eigenvalues, which is mathematically equivalent to prcomp.

To choose the number of CpGs, we compared PCA in ONT on nested sets of the top 100,000, 200,000, 500,000 and 1 million variable CpGs. For each smaller set, we measured recovery of the 1-million-CpG PCs as the highest absolute correlation with any of the top 10 PCs from the 1-million set. We also measured the variance in each covariate explained jointly by the top 10 PCs. PC structure was largely stable from 500,000 CpGs, but sex and ONT chemistry continued to be better captured up to 1 million, so we used 1 million CpGs on both platforms. This comparison was not performed in PacBio because of computational limitations.

To identify sources of variation, we regressed each of the top 10 PCs jointly on all technical covariates, biological covariates, and white blood cell proportions, in samples with blood counts available (3,840 PacBio and 397 ONT). For each covariate, we calculated the partial R^2^ as the difference in R^2^ between the full model and a reduced model excluding that covariate. We tested its significance with an F-test comparing the two nested models. Because neutrophil and lymphocyte proportions were almost perfectly inversely correlated, we report models including neutrophil proportion and excluding lymphocyte proportion.

### Cross-platform concordance

We assessed concordance in the 835 individuals sequenced on both platforms, using non-imputed methylation values at hq-CpGs retained on both platforms. For each individual, we calculated Pearson correlation between platforms across CpGs. We also calculated a mean-centered correlation after subtracting each CpG’s mean across the 835 individuals, separately for each platform. For each CpG, we calculated the mean methylation of each platform across individuals and compared them in a Bland-Altman analysis. The mean difference (ONT minus PacBio) was taken as the bias, and the 95% limits of agreement as the bias ± 1.96 SD of the differences. Per-CpG concordance was calculated as the Pearson correlation between platforms across individuals and summarized within deciles of between-person methylation variance. The relationship between each individual’s mean-centered correlation and their mean coverage on each platform was summarized with locally weighted scatterplot smoothing (LOWESS).

### Validation of array-trained epigenetic clocks

We estimated epigenetic age using four array-trained clocks implemented in pyaging (v0.5.7) [62]. We assessed the Horvath 2013 pan-tissue clock [8], the Horvath 2018 skin and blood clock [50], the Zhang 2019 elastic net blood clock [51] and AltumAge [52].

Clock CpGs were mapped from array probe identifiers to GRCh38 coordinates and matched the hq-CpG matrices, and methylation values were rescaled from 0-100 to 0-1. Clock CpGs absent on a platform were filled with pyaging with each clock’s stored reference values. We applied each clock’s preprocessing and postprocessing as implemented in pyaging. For the Zhang clock, methylation values were first standardized using parameters from its training data. Horvath 2013 and 2018 predictions were converted back to years using the anti-log-linear age transformation. Analyses included all samples with recorded age (10,754 PacBio and 1,857 ONT).

For each clock, we assessed performance using the Pearson correlation (r) between predicted and chronological age, which reflects how well the clock ranks individuals by age, and the mean absolute error (MAE), the average absolute difference between predicted and chronological age in years. To assess the effect of coverage, we divided samples into equal-sized bins of mean coverage: 10 bins for PacBio (about 1,075 samples each) and 5 bins for ONT (about 372 samples each). Within each bin, we calculated r and MAE and plotted them at the bin’s median coverage.

### Comparison with AoU haplotype-resolved methylation files

The August 2026 AoU release included haplotype-tagged (hap1 and hap2) BAM files and BED files of CpG methylation for PacBio samples [59]. These BED files were generated with pb-CpG-tools v3.0.0, whereas our files were generated with v2.3.2. According to the pb-CpG-tools documentation [40], the changes from v2 to v3 concern the command-line interface and add a header in the output format. It notes that the changes do not alter how site-level methylation is estimated under the model pileup mode, which both versions use. The AoU BED files were restricted to a minimum coverage of 4 reads on each haplotype, unlike ours that used a minimum coverage of 4 in total for unphased calls. Reads not assigned to a haplotype (haplotype tag = 0) were included in the combined output but not in the hap1 and hap2 files and were therefore not represented in the AoU haplotype-resolved files [37].

To assess agreement between AoU-provided files and our unphased estimates, we randomly selected 100 PacBio participants each, matching by participant ID. For each participant, we combined the hap1 and hap2 BED files into a single estimate per CpG. At each CpG, coverage was calculated as the sum of read coverage on the two haplotypes. Methylation was calculated by multiplying each haplotype’s model-based methylation estimate by its read coverage, adding the two products, and dividing the combined coverage. The aggregated methylation is therefore a coverage-weighted mean of the two haplotype estimates, so the haplotype with more reads contributes more to the final value. CpGs present in only one haplotype kept that file’s methylation and coverage values unchanged.

We merged the 100 aggregated AoU-provided files and our 100 unphased BED files into per-chromosome methylation and coverage matrices separately using the same specifications. We then applied the same CpG filters to both sets: removal of CpGs present in less than 90% of the 100 samples, removal of CpGs overlapping long-read dark regions, and removal of CpGs within 5 bp of a common SNP. We recorded the number of CpGs remaining after each filter in both sets.

Agreement was assessed at CpGs retained in both sets, using non-imputed values. First, we calculated the mean methylation of each CpG across the 100 samples in each set and computed the Pearson correlation between the two sets of means. Second, for each participant, we calculated the Pearson correlation between the two sets across all shared CpGs (per sample agreement) and related it to the participant’s mean coverage. Third, for each CpG, we calculated the Pearson correlation between the two sets across the 100 participants (per-CpG agreement). Finally, we assessed the per-CpG agreement within the deciles of between-person SD of methylation in our data.

### Software and computing

Analyses and computations were performed in JupyterLab notebooks within the AoU Researcher Workbench (Verily Workbench 2.0) [63]. Methylation extraction, matrix construction, and quality control were implemented as Workflow Description Language (WDL) workflows run on Cromwell [64]. Analyses used bedtools, awk, Python (pandas, NumPy, matplotlib, pyaging) and R (data. table). Figures were generated using matplotlib.

### Use of Large Language Models (LLM)

We used Claude (Anthropic) to assist with organizing, commenting, and documenting the analysis code for the GitHub repository and debugging code scripts. The LLM was not used to design the study, choose analysis methods, generate or analyze data, or interpret results. No participant-level data from All of Us was shared with LLM at any time. All code, analyses and text were written or reviewed, verified, and approved by the authors, who take full responsibility for the content of this manuscript.

## Supporting information

Sample- and CpG-level quality control for PacBio and ONT All of Us long-read methylation data

Technical and biological sources of variation for long-read DNAm data

Comparison of 100 AoU provided phased BED files with the 100 unphased BED files we generated using aggregated BAMs provided by AoU

## Supplementary Information

The supplementary information includes:

Additional file 1: Sample- and CpG-level quality control for PacBio and ONT All of Us long-read methylation data, Figures S1-S3

Additional file 2: Technical and biological sources of variation for long-read DNAm data, Figures S1-S8

Additional file 3: Comparison of 100 AoU provided phased BED files with the 100 unphased BED files we generated using aggregated BAMs provided by AoU, Table S1, Figures S1-S2

## Declarations

### Ethics approval and consent to participate

Participants in the All of Us Research Program provided informed consent to the program, and the All of Us research protocol was approved by the NIH All of Us Institutional Review Board.

## Consent for publication

Not applicable

## Availability of data and materials

Individual-level All of Us data, including long-read sequencing data, cannot be shared publicly because of participant privacy protections. They are available to the registered researchers with Controlled Tier access through the All of Us Researcher Workbench. The quality-controlled CpG methylation and coverage matrices for PacBio and ONT lrWGS generated in this study, together with the associated QC files, will be made available to the registered All of Us researchers with Controlled Tier access through the Researcher Workbench, following All of Us Data Sharing and Dissemination Policies. All code used for the data processing, quality control and analysis will be made publicly available on GitHub (https://github.com/sarbani-t/aou-longread-methylation) upon publication, with an archived release on Zenodo.

## Authors’ contributions

S.T. and B.L.P. contributed to study conception. S.T. performed the data analyses, interpreted the data, and wrote the main manuscript. J.L.L., S.C. and N.J. contributed in extracting and organizing the covariate data from All of Us, used in the study. L.S.C. helped in revision of the manuscript. B.L.P. supervised the study, contributed to data interpretation, and revision of the manuscript. All authors read and approved of the final manuscript.

## Acknowledgements

We gratefully acknowledge All of Us participants for their contributions. We also thank the National Institute of Health’s All of Us Research program for making available the participant data examined in this study, and the All of Us Sequencing Centers (Baylor College of Medicine, Broad Institute, HudsonAlpha, Johns Hopkins University and the University of Washington) for generating the long-read sequencing data.

