## Supplementary material for "Characterization of DNA methylation profiles obtained from long-read sequencing of 12,983 All of Us participants": Sample- and CpG-level quality control for PacBio and ONT All of Us long-read methylation data

### Additional file 1: Sample- and CpG-level quality control for PacBio and ONT All of Us long-read methylation data

##### Supplementary Note 1

**PacBio.** Of 12,289 PacBio BAM files with MM/ML methylation tags, 27 were duplicates, leaving 12,262 unique samples. We removed 448 samples flagged by AoU quality control before methylation extraction. A further 25 samples, flagged in an updated AoU QC release after the matrices were built, were removed from the final matrices, giving 11,789 samples (473 AoU-flagged samples in total).

PacBio CpG sites were called de novo in each sample, so the starting CpG set (46,963,851) is the union of sites across all samples. Because of this, the 90% sample-presence filter removed most sample-specific sites, including most CpGs in dark regions. Only 858 dark-region CpGs remained to be removed afterwards. CpGs within ±5 bp of a SNP with MAF > 1% were removed. Remaining missing values were imputed with each CpG’s median across samples.

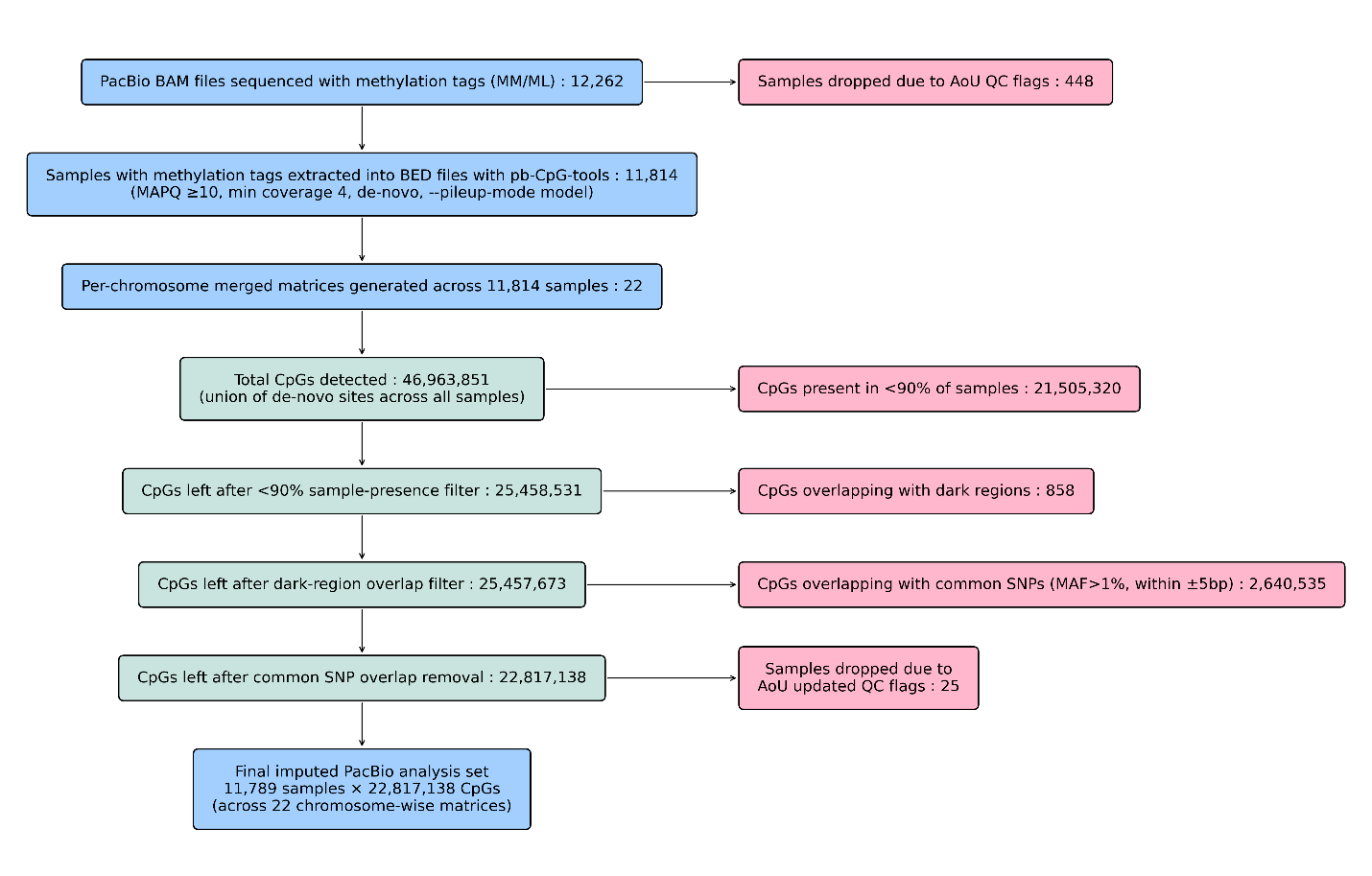

**Fig. S1** Quality-control workflow for PacBio samples and CpGs. Blue boxes show sample-level steps, green boxes show CpG-level steps, and pink boxes show the samples or CpGs removed at each step. Methylation was extracted with pb-CpG-tools v2.3.2 (pileup model, *de novo* CpG sites, mapping quality ≥ 10, coverage ≥ 4), and per-chromosome matrices were merged across samples. CpGs were removed if present in fewer than 90% of samples, if they overlapped dark regions, or if they lay within ±5 bp of a common SNP (MAF > 1%).

##### Supplementary Note 2

**ONT.** Of the 2,029 ONT samples, 1,162 were basecalled with 5mC-only models and 867 with joint 5mC+5hmC models. For joint models, only the 5mC calls were used.

ONT samples were called at reference CpG sites, so the starting set (27,659,493) was more uniform across samples. The 90% sample-presence filter removed 884,838 CpGs and 345,897 dark-region CpGs were left for the dark-region filter to remove. CpGs within ±5 bp of a SNP with MAF > 1% were removed. Remaining missing values were imputed with each CpG’s median across samples.

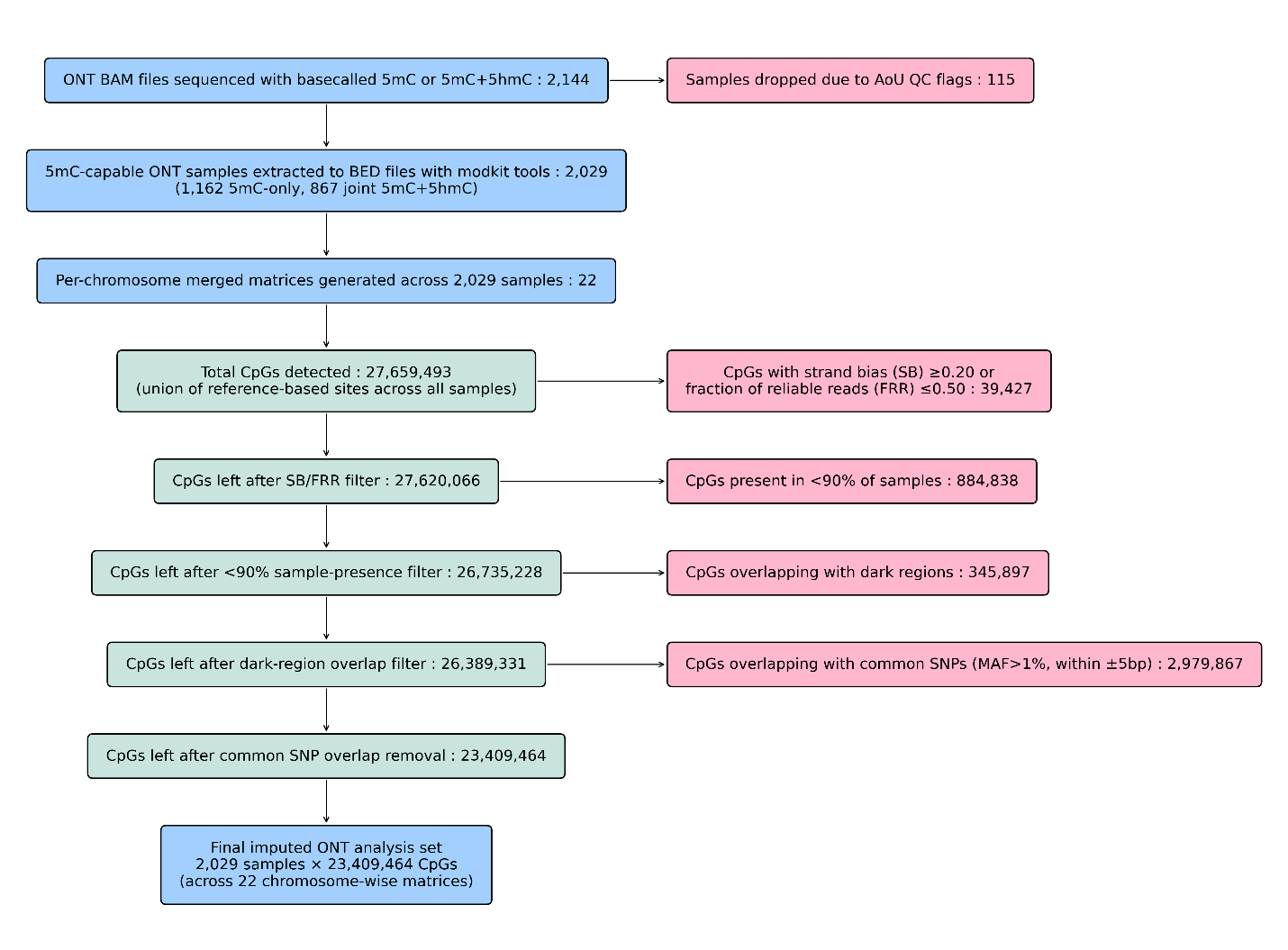

**Fig. S2** Quality-control workflow for ONT samples and CpGs. Box colors are as in Fig. S1. Methylation was extracted with modkit v0.6.4 at reference CpG sites, with both strands combined. CpGs with strand bias (SB) ≥ 0.2 or fraction of reliable reads (FRR) ≤ 0.5 were removed first (Fig. S3), followed by the 90% sample-presence, dark-region and SNP filters.

##### Supplementary Note 3

**Strand bias and fraction of reliable reads.** For each CpG in the 500 randomly selected ONT samples, we pooled the modkit read counts across samples, keeping the two strands separate. We calculated the methylation rate on each strand as the number of reads called as 5mC divided by the number of valid calls on that strand. Strand bias (SB) was the absolute difference between the forward- and reverse-strand methylation rates. The fraction of reliable reads (FRR) was the number of valid calls divided by the total of valid calls and calls failing modkit’s confidence threshold, counted across both strands. CpGs with SB of at least 0.2 or FRR of 0.5 or less (39,427; 0.14%) were removed from all 2,029 ONT samples.

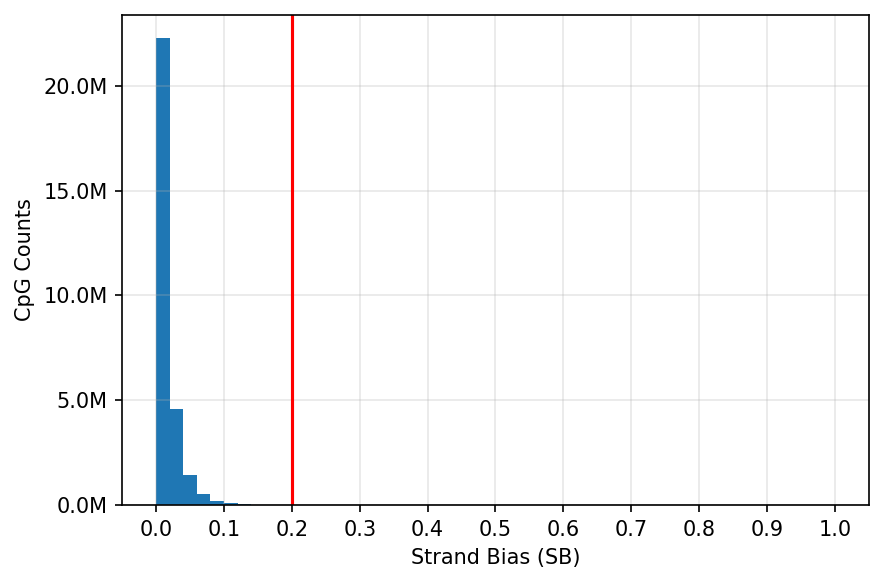

**b**

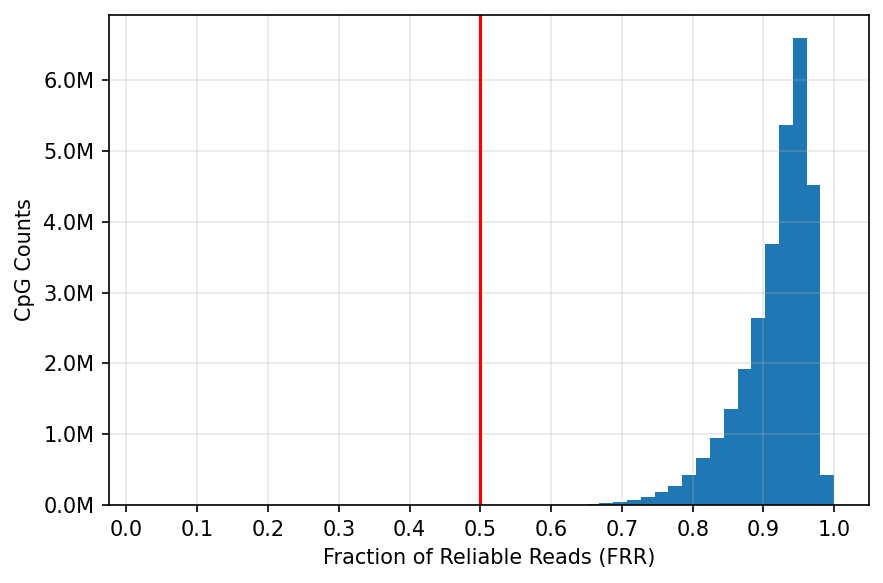

**a**

**Fig. S3** Strand bias and fraction of reliable reads across ONT CpGs. **a** Distribution of per-CpG fraction of reliable reads (FRR). **b** Distribution of per-CpG strand bias (SB). Both metrics were computed from strand-specific modkit output for 500 randomly selected ONT samples, with read counts pooled across samples at each CpG (Supplementary Note )3. Red lines mark the cutoffs (SB = 0.2, FRR = 0.5). CpGs with SB ≥ 0.2 or FRR ≤ 0.5 (n = 39,427; 0.14%) were removed from all ONT samples.
