## Supplementary material for "Characterization of DNA methylation profiles obtained from long-read sequencing of 12,983 All of Us participants": Technical and biological sources of variation for long-read DNAm data

### Additional file 2: Technical and biological sources of variation for long-read DNAm data

##### Supplementary Note 1

**Joint regression of PCs on covariates.** For each of the top 10 PCs, we fitted a linear regression with all technical covariates, biological covariates and white blood cell (WBC) proportions as predictors. Categorical covariates were entered as indicator variables. The partial R² of a covariate is the R² of the full model minus the R² of the same model without that covariate. Its significance was tested with an F-test comparing the two models. Lymphocyte proportion was excluded because it was highly correlated with neutrophil proportion (Figs. S4).

When two covariates carry the same information, the model attributes it to one of them, and the other gets a partial R² of zero. In PacBio, sequencing instrument and methylation caller were perfectly associated (Fig. S3), so the instrument’s partial R² is zero for every PC (Fig. S1). In ONT, each sequencing center used its own basecaller versions, so the center’s partial R² is zero once the methylation caller is in the model (Fig. S2).

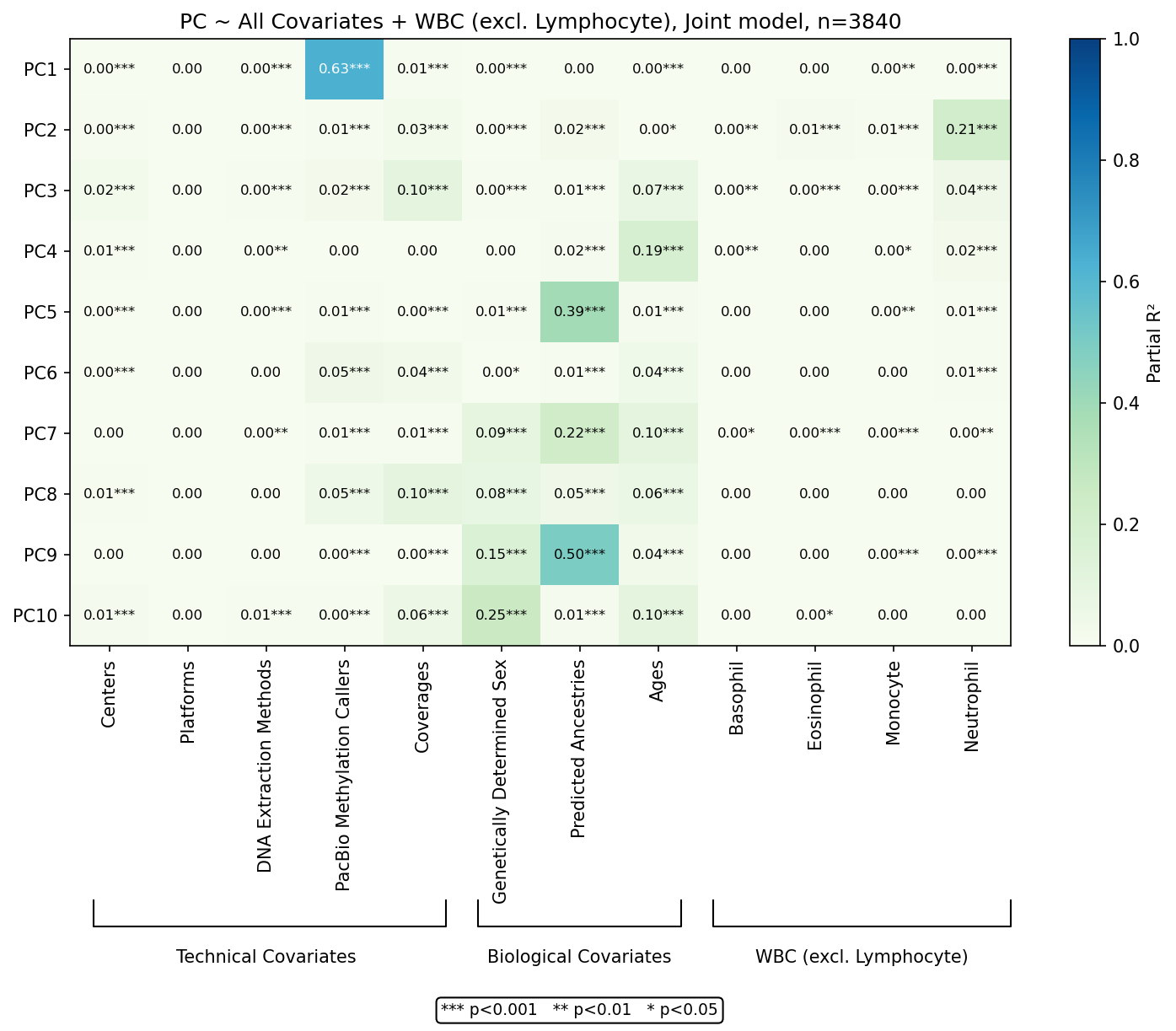

**Fig. S1** Association (partial R²) of each covariate with each of PC1-PC10 in PacBio samples with WBC counts (n = 3,840), from a joint regression of each PC on all covariates (Supplementary Note 1). Lymphocyte proportion was excluded because of collinearity with neutrophil proportion. Asterisks mark significance (*p < 0.05, **p < 0.01, ***p < 0.001). Sequencing instrument has a partial R² of zero because it is perfectly associated with methylation caller (Fig. S3).

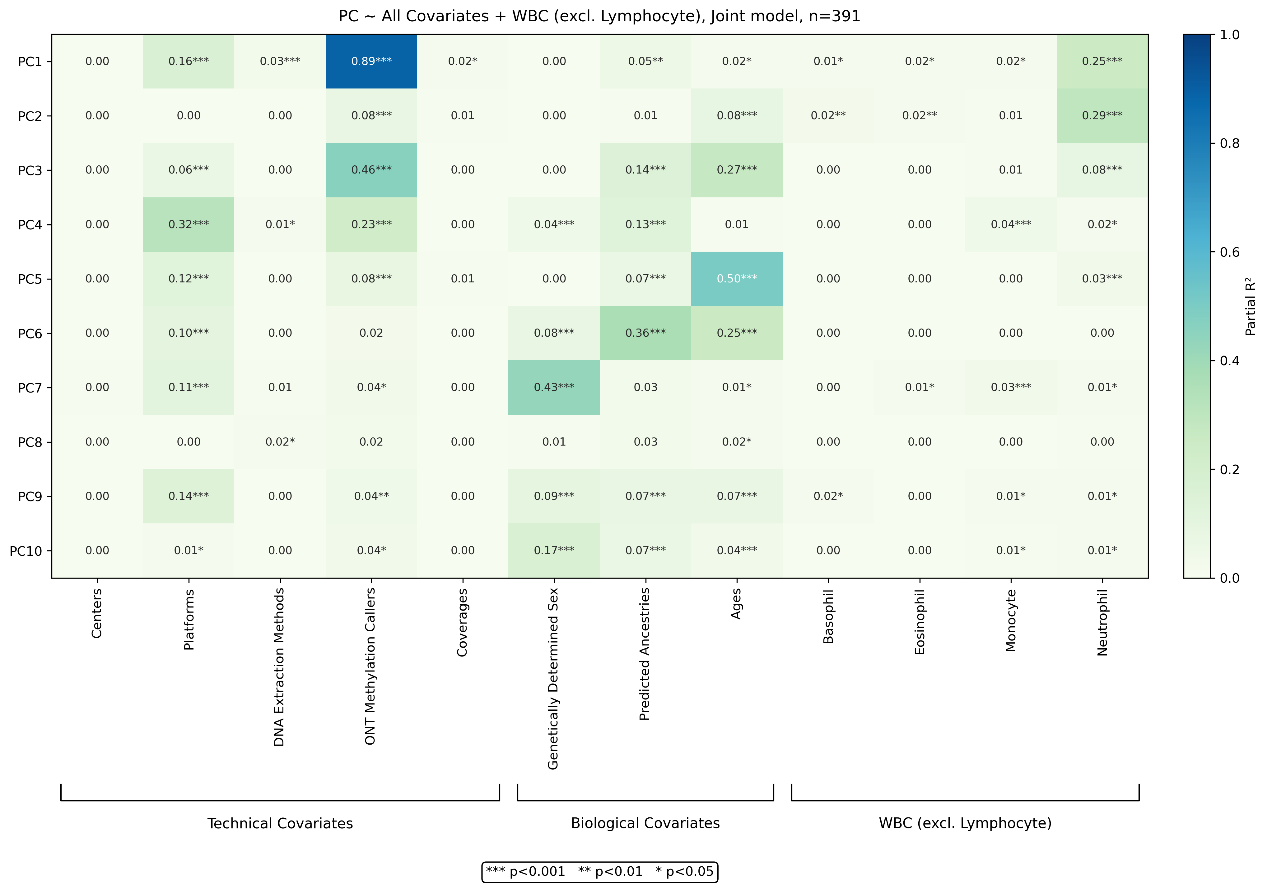

**Fig. S2** Association of PCs with technical, biological and white blood cell covariates in ONT (n = 397). Sequencing center has a partial R² of zero because each center used its own methylation callers (Fig. S3).

##### Supplementary Note 2

**Association between covariates**. Associations between pairs of technical covariates (Figs. S3, S4) were measured with Cramér’s V for pairs of categorical covariates and with the correlation ratio for a categorical covariate against coverage. Both range from 0 (no association) to 1 (complete association). Associations between WBC proportions (Figs. S5, S6) are absolute Pearson correlations.

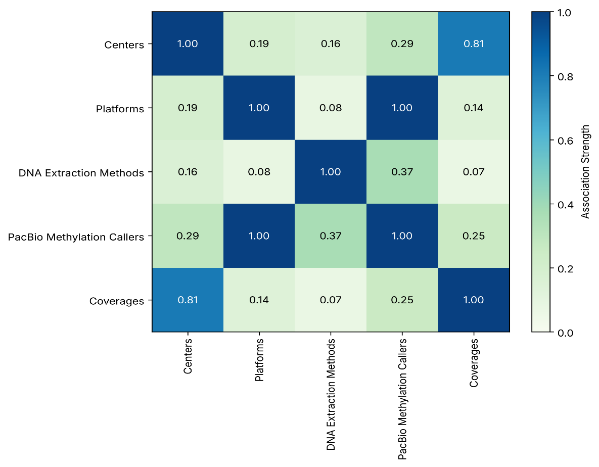

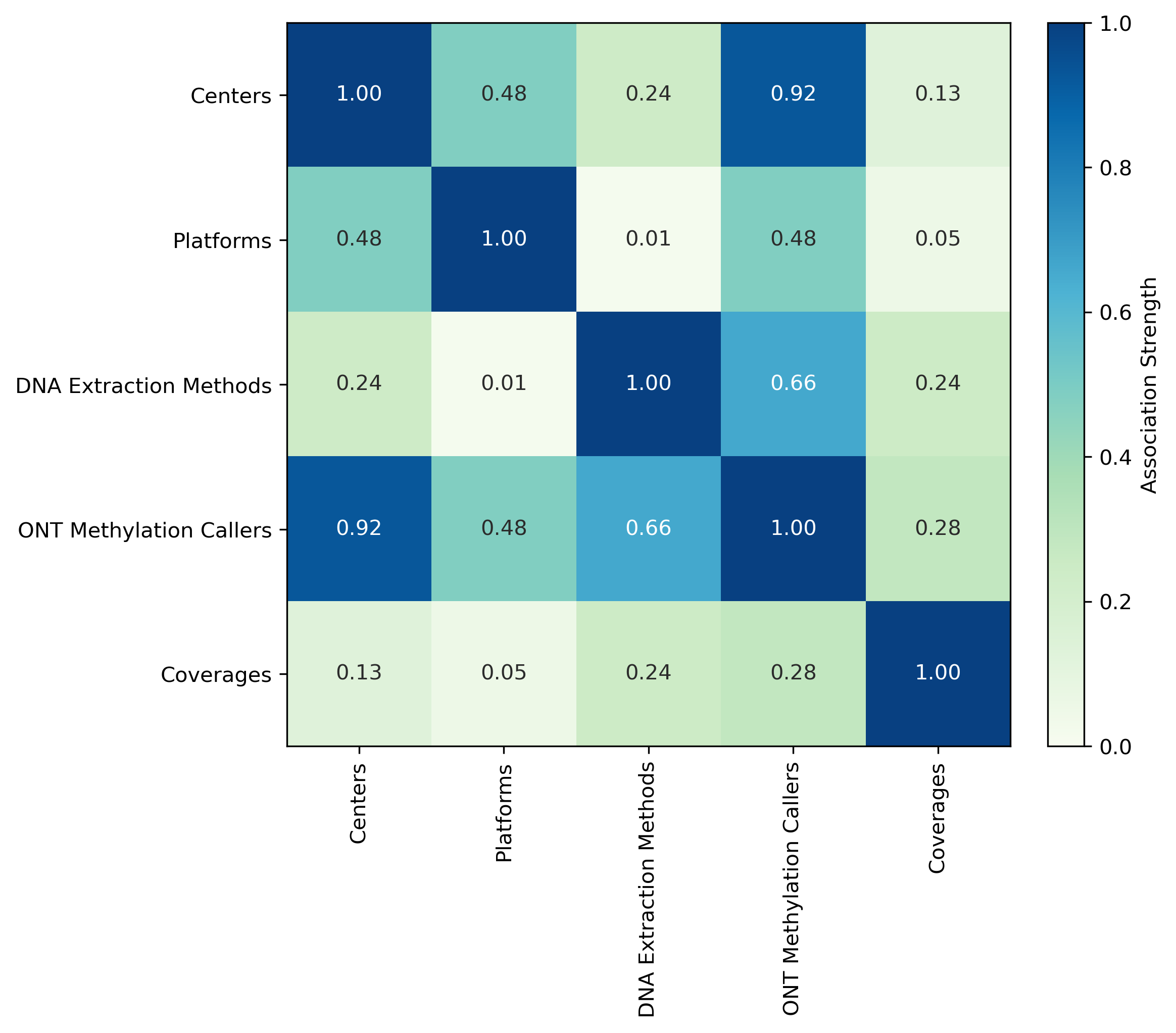

**b**

**a**

**Fig. S3** Pairwise association among technical covariates in PacBio and ONT. **a** Association strength between sequencing center, sequencing instrument (platform), DNA extraction method, methylation caller and coverage in PacBio samples. Sequencing instruments correspond to Revio and Sequel IIe. **b** Association strength between technical covariates for ONT samples. Sequencing instruments correspond to pore chemistry (R9.4.1 or R10.4.1).

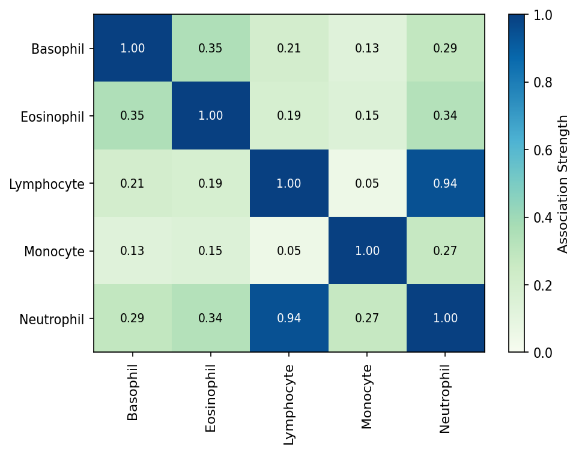

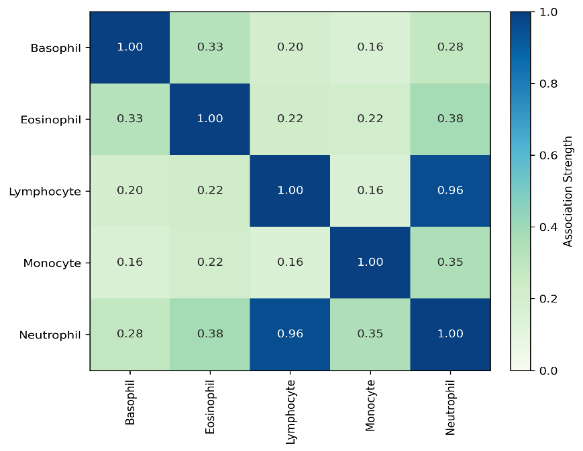

**b**

**a**

**Fig. S4** Pairwise correlation among white blood cell proportions in PacBio and ONT. **a** Absolute Pearson correlation between EHR-derived basophil, eosinophil, lymphocyte, monocyte and neutrophil proportions in PacBio samples. **b** Absolute Pearson correlation between EHR-derived basophil, eosinophil, lymphocyte, monocyte and neutrophil proportions for ONT samples.

##### Supplementary Note 3

**Samples used for building the scatter plots**. PCs were computed from 10,754 PacBio and 1,857 ONT samples with complete age and genetic ancestry data. Covariate associations were analyzed in the subset with EHR-derived WBC counts: 3,840 PacBio and 397 ONT samples.

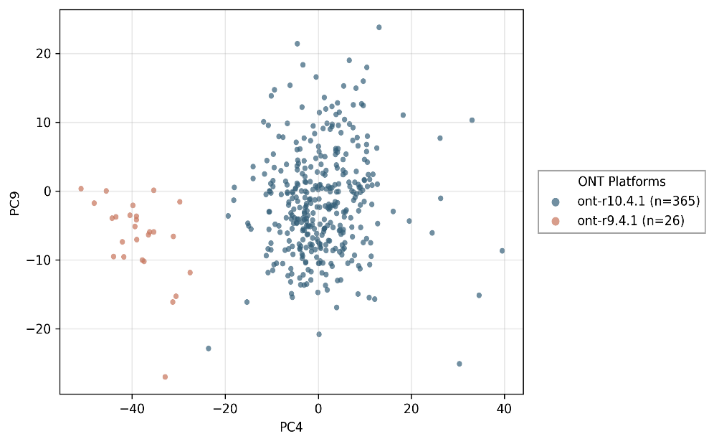

**Fig. S5** Pore chemistry captured by ONT principal components. PC4 against PC9 in ONT samples, colored by flow-cell pore chemistry. PC4 separates R9.4.1 from R10.4.1 samples (partial R² = 0.32; Fig. S2).

**b**

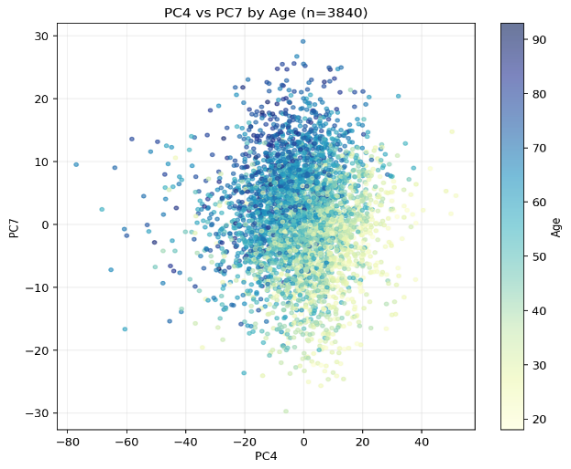

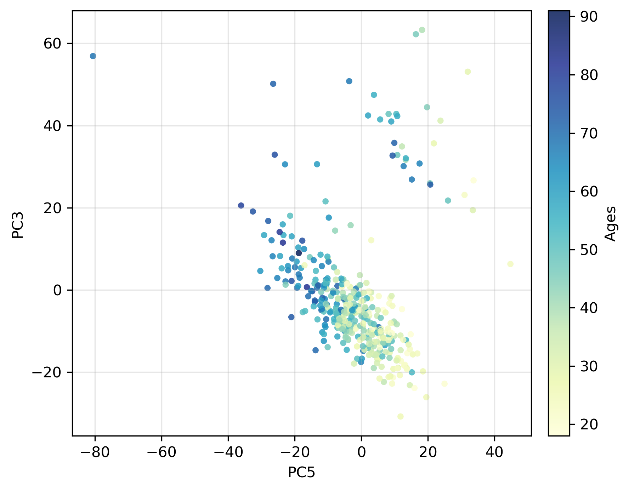

**a**

**Fig. S6** Principal components associated with age. **a** PacBio PC4 against PC7. **b** ONT PC5 against PC3. Points are colored by chronological age (years). Age was most strongly associated with PC4 in PacBio (partial R² = 0.19) and PC5 in ONT (partial R² = 0.50)

**b**

**a**

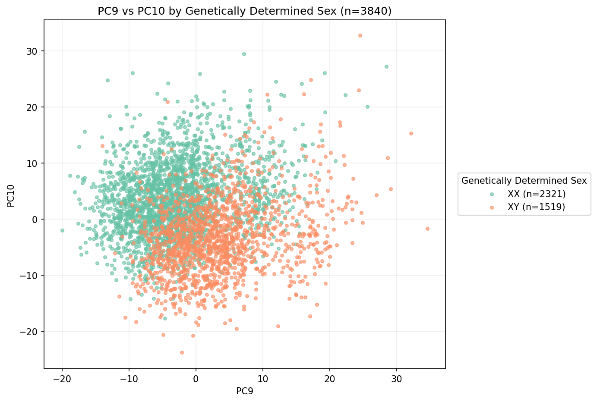

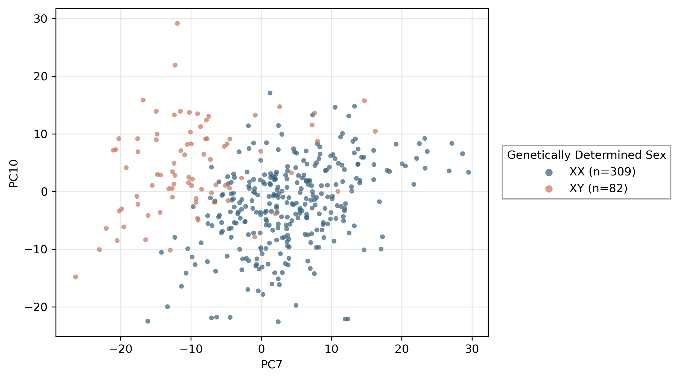

**Fig. S7** Principal components associated with genetically determined sex. **a** PacBio PC9 against PC10. **b** ONT PC7 against PC10. Points are colored by genetically determined sex. Sex was most strongly associated with PC10 in PacBio (partial R² = 0.25) and PC7 in ONT (partial R² = 0.43).

##### Supplementary Note 4

**Cross-platform agreement and sequencing coverage**. For each of the 835 individuals sequenced on both platforms, we calculated the mean-centered correlation between PacBio and ONT methylation. Each CpG’s mean across individuals was first subtracted on each platform, and the Pearson correlation was then taken across non-imputed hq-CpGs. This removes the methylation pattern shared by all individuals and measures agreement on person-specific variation. We plotted these correlations against each platform’s mean coverage, with a LOWESS fit (locally weighted scatterplot smoothing). Agreement rose with PacBio coverage up to about 25x and then levelled off, and did not change with ONT coverage.

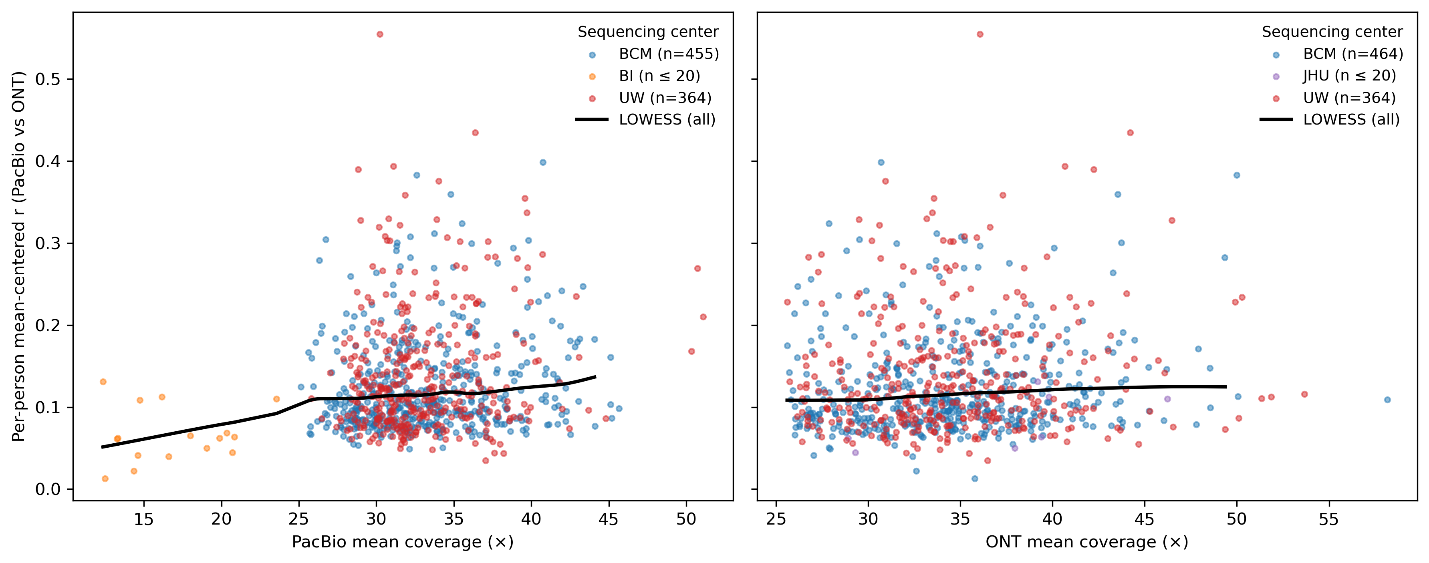

**Fig. S8** Mean-centered Pearson correlation (r) between PacBio and ONT methylation for each of 835 individuals sequenced on both platforms, plotted against **a** PacBio mean coverage and **b** ONT mean coverage. Mean-centered correlations were calculated after subtracting each CpG’s mean across the 835 individuals on each platform. Points are colored by sequencing center on that platform. The black line is a LOWESS fit across all individuals.
