## Supplementary material for "Characterization of DNA methylation profiles obtained from long-read sequencing of 12,983 All of Us participants": Comparison of 100 AoU provided phased BED files with the 100 unphased BED files we generated using aggregated BAMs provided by AoU

### Additional file 3: Comparison of 100 AoU provided phased BED files with the 100 unphased BED files we generated using aggregated BAMs provided by AoU

##### Supplementary Note 1

**Aggregating AoU haplotype-resolved files and applying QC.** For each of the 100 randomly selected PacBio participants, we combined the AoU haplotype 1 and haplotype 2 methylation files into one estimate per CpG. Coverage was the sum of the reads on the two haplotypes. Methylation was the average of the two haplotype values, each weighted by its coverage. We then applied the same CpG filters to both our unphased set and the aggregated AoU set: presence in at least 90% of samples, removal of dark regions, and removal of CpGs within 5 bp of common SNPs (Table S1). The AoU files keep a CpG only if each haplotype has at least 4 reads, and they exclude reads not assigned to a haplotype. Our files keep a CpG with at least 4 reads in total. As a result, many more AoU CpGs fell below the 90% presence filter. The table shows the number of CpGs in 100 PacBio participants at each filtering step, with the percentage of the total in parentheses.

**Table S1** CpGs retained at each quality-control step in unphased and AoU aggregated PacBio matrices.

| **Number of CpGs** | **Our unphased**  **PacBio matrices (%)** | **AoU aggregated**  **PacBio matrices (%)** |
| --- | --- | --- |
| Total | 30292184 (100) | 30396091 (100) |
| After 90% presence filter | 25750579 (85) | 17759711 (58.4) |
| After dark region removal | 25568177 (84.4) | 17758970 (58.4) |
| After SNP-CpG overlap removal | 22920873 (75.7) | 15574858 (51.2) |

##### Supplementary Note 2

**Per-sample comparison.** For each participant, we calculated the Pearson correlation between our methylation levels and the aggregated AoU levels across all shared CpGs.

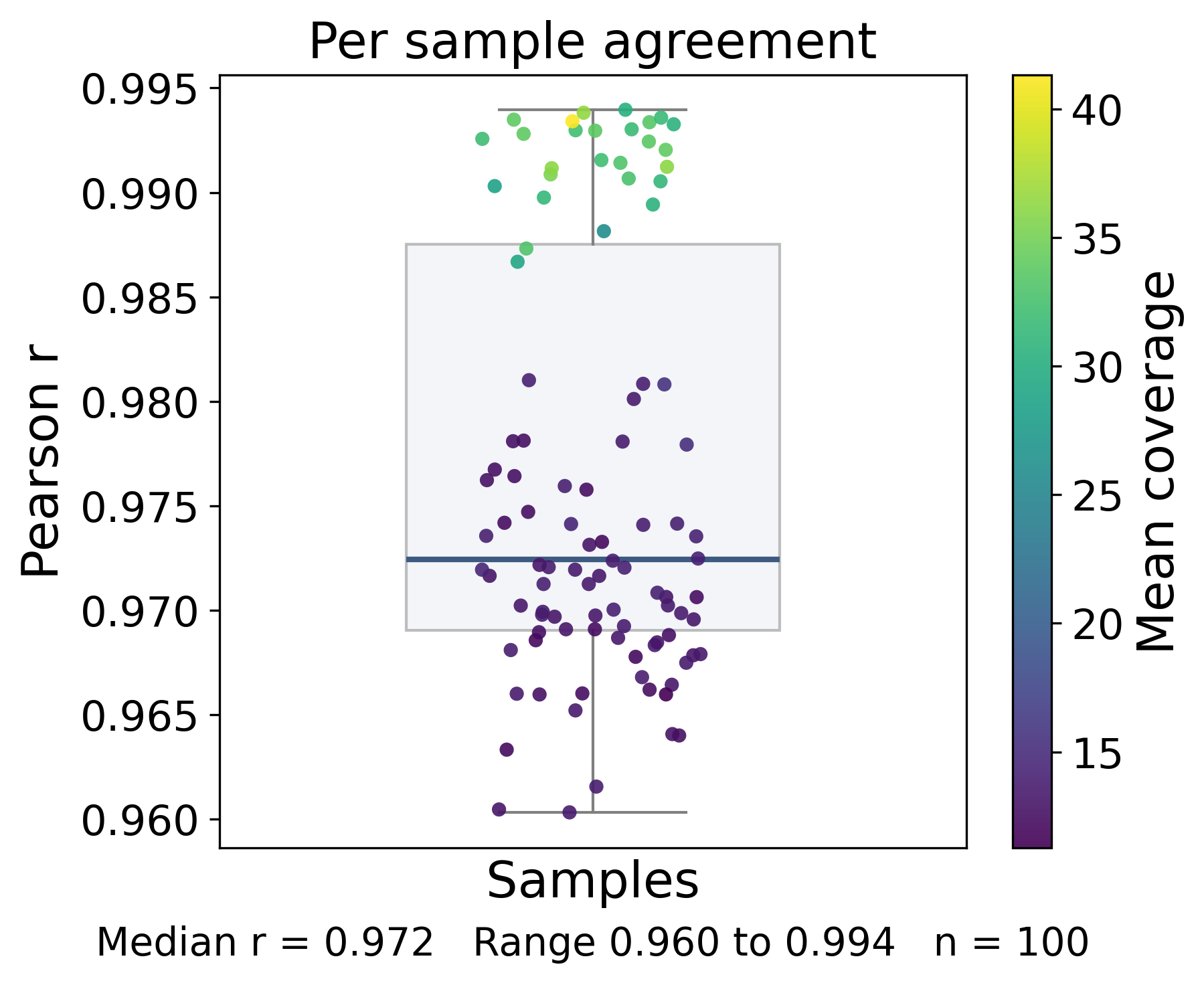

**Fig. S1** Per-participant agreement between unphased and AoU aggregated PacBio data. Pearson correlation between our methylation and the AoU aggregated methylation across shared CpGs for each of 100 participants. Each point is one participant, colored by mean coverage. The box shows the median and interquartile range, and whiskers extend to 1.5 × the interquartile range.

##### Supplementary Note 3

**Per-CpG comparison**. At each shared CpG, we calculated the mean methylation across the 100 participants in each set and correlated these means across CpGs. We also calculated, at each shared CpG, the Pearson correlation between the two sets across the 100 participants. We then grouped CpGs into deciles of the standard deviation of our methylation across participants.

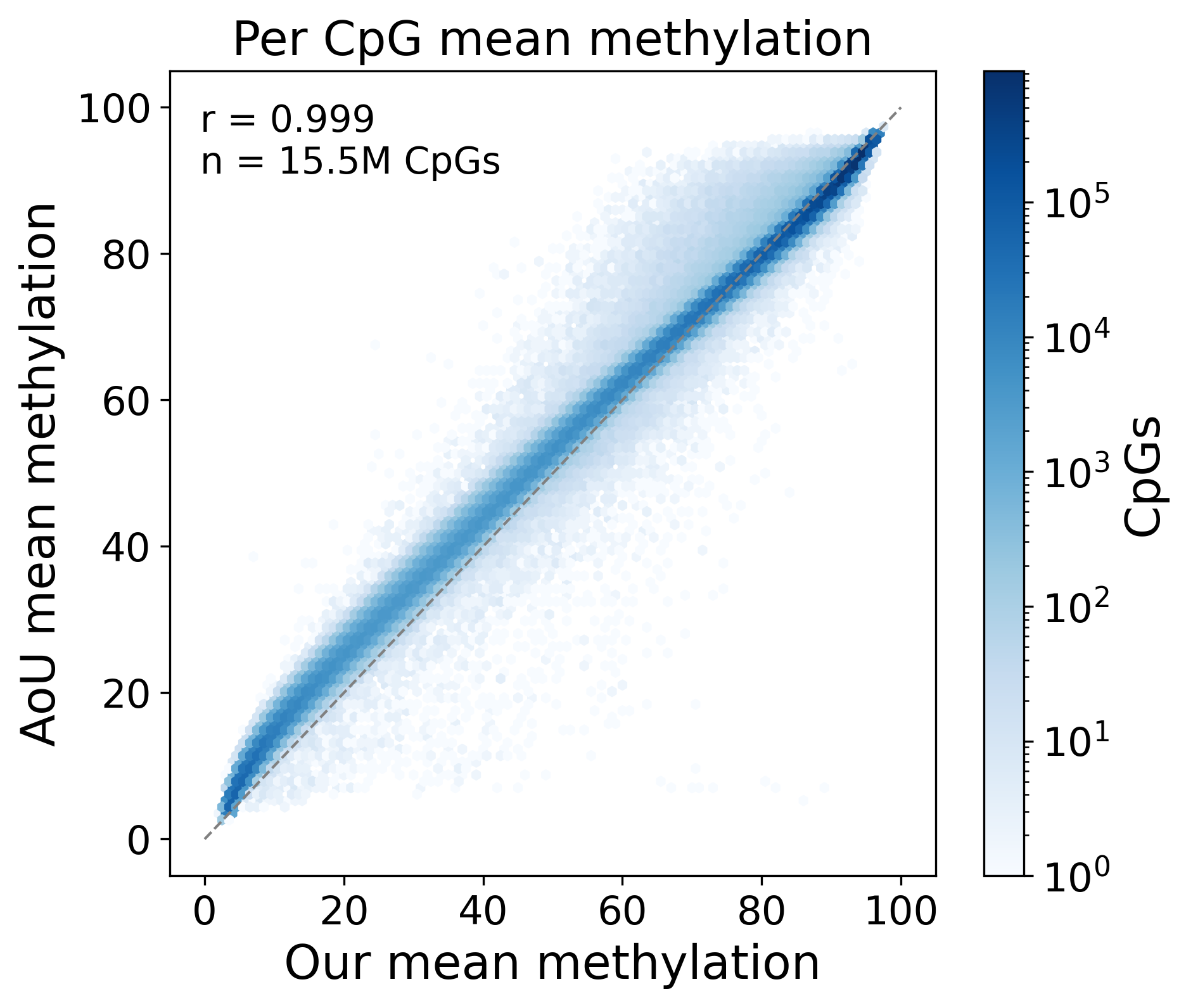

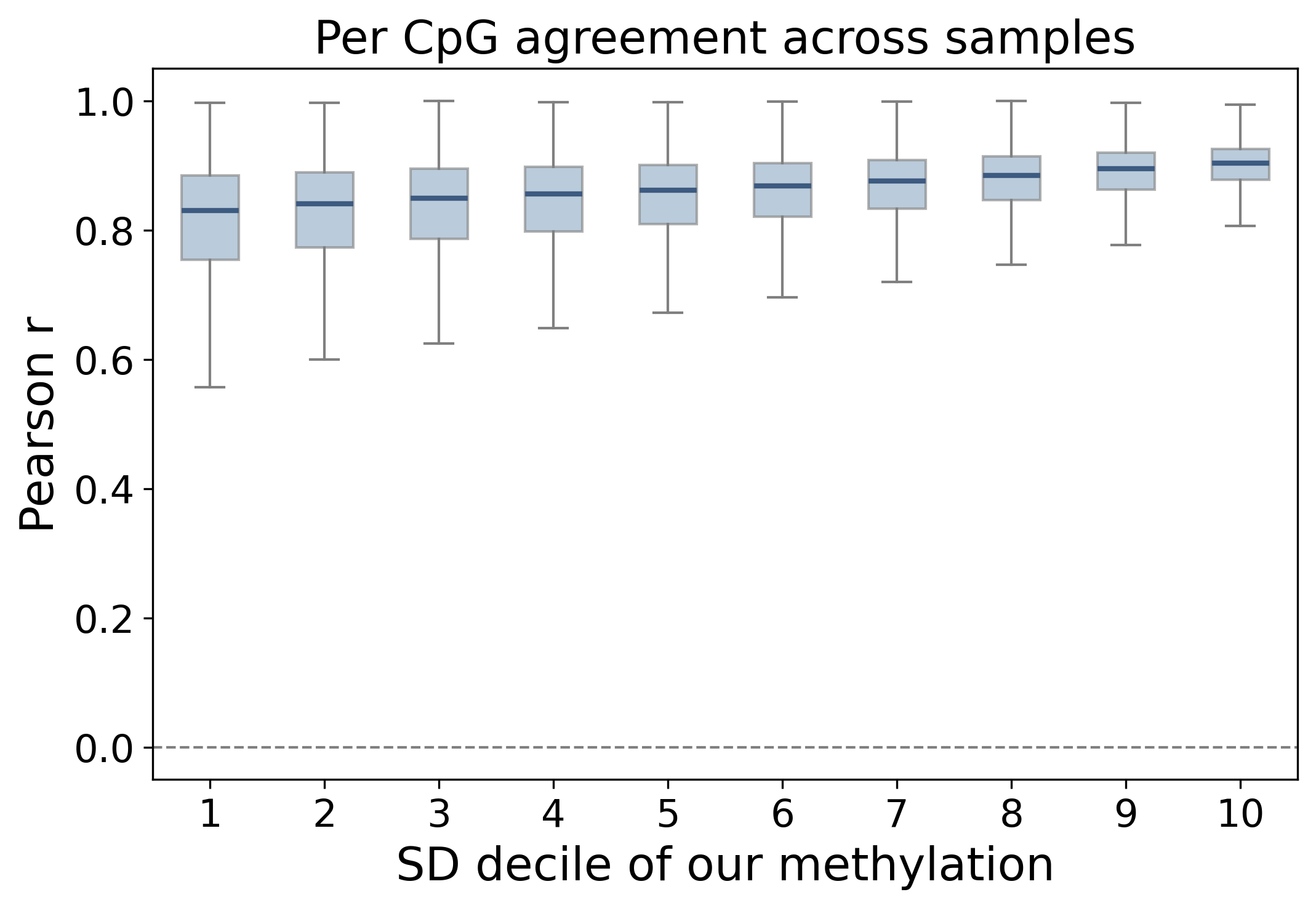

**Fig. S2** Per-CpG agreement between unphased and AoU aggregated PacBio data by variability. Pearson correlation between the two sets across 100 participants at each shared CpG, by decile of the standard deviation of our methylation across participants (1 = least variable). Boxes show the median and interquartile range, and whiskers extend to 1.5 × the interquartile range. Outlying points are not shown.
